# XIAP deficiency and a sulfidogenic ecotype limit butyrate availability in the ileum

**DOI:** 10.64898/2026.12.23.776358

**Authors:** Akshat Joshipura, Jagadrupa Sahoo, Tingting Zheng, Denis Grigorev, Khoa Co, Silvia Bolsega, Jeff Hubbel, Brian Meehan, Karin Kleigrewe, Katja Steiger, Klaus Neuhaus, Marijana Basic, Percy Knolle, Melanie Schirmer, Monica Yabal

## Abstract

Inflammatory bowel disease (IBD) has been hypothesised to be a condition driven by a “starved gut” and is an energy-deficiency disease. This hypothesis is based on groundbreaking studies of impaired uptake of short-chain fatty acids (SCFAs) by colonocytes from patients with ulcerative colitis (UC). Thus, SCFA supplementation is currently being pursued as a therapeutic intervention to alleviate disease symptoms. However, less is known about Crohn’s disease (CD) and the role of the microbiome in modulating these metabolic processes. In this study, we thus set out to test the supplementation of butyrate in a CD mouse model known to be deficient in this SCFA, the X-linked inhibitor of apoptosis protein (XIAP)-deficient model. In this model, inflammation is restricted to the terminal ileum and is associated with microbial dysbiosis. Unlike their wild-type counterparts, *Xiap^-/-^* mice failed to accumulate butyrate despite successful delivery. The *Xiap^-/-^* host response to butyrate was therefore muted and limited to a modest reduction in interferon, IL-6 and TNF signalling. We attribute this to the persistence of a bloom of the sulfidogenic *Desulfovibrio* sp009773975, a strain with unique adaptations for an inflamed host. We propose that both host- and microbiome-derived factors can impede butyrate uptake and should be taken into consideration in future SCFA interventions of IBD patients.

## Introduction

A specific feature of Crohn’s disease (CD) is that inflammation is closely linked with microbial dysbiosis. This dysbiosis is often characterised by decreases in specific short-chain fatty acid (SCFA) producers, leading to greater fluctuations in SCFA levels, such as reduced butyrate, compared to patients with ulcerative colitis (UC)^1,2^. Upon uptake, SCFAs can be metabolised in host tissues by entering the tricarboxylic acid cycle after conversion to acetyl-CoA (acetate) or succinyl-CoA (propionate), thereby providing energy^3^. Alternatively, acetyl-CoA can be used for lipogenesis and succinyl-CoA for gluconeogenesis. Collectively, the SCFAs contribute an estimated 5–10% of the host’s energy requirements^3,4^.

Among SCFAs, butyrate is the most studied and is a known potent inhibitor of histone deacetylases (HDACs). Butyrate, and to a lesser extent propionate, inhibit HDACs, altering gene expression in T cells, macrophages, and dendritic cells towards a more tolerogenic state^5–8^. Intriguingly, one study suggests that, in contrast, butyrate can promote inflammation in human macrophages^9^. Thus, the impact of butyrate on signalling processes can be cell-type- and context-dependent. There is consensus on the role of butyrate in the colon, where it is the preferred energy source of colonocytes. The luminal concentration of butyrate in humans and animals has been estimated at 10–20 mM^10^. Ninety-five per cent of butyrate in the colon is absorbed by colonocytes, for which it serves as a dominant energy source via β-oxidation and the tricarboxylic acid cycle^11^. Based on *in vitro* studies, butyrate is estimated to provide ∼70% of colonocytes’ total energy needs^12^.

As disease states are associated with reduced butyrate levels, many clinical and preclinical studies have been undertaken to ameliorate symptoms. The methods used to increase butyrate in both murine models and humans vary widely, ranging from oral and enema treatments to butyrogenic diets and combination therapies^13^. Clinical trials have showed moderate success in improving clinical parameters. As of 2026, results from 13 of 16 studies point toward a favourable prognosis with increased local butyrate levels. In one such study, 60 mL of 100 mM sodium butyrate (NaB), administered for 4–8 weeks, decreased the disease activity index in UC patients^14^. Another study reported maintained remission in UC patients who received 60g oat bran as an intervention (confirmed increased faecal butyrate)^15^. Another controlled trial ruled out any benefits of butyrate enemas administered at night^16^.

In paediatric patients newly diagnosed with CD or UC, one randomised, placebo-controlled trial across multiple centres reported that a 150 mg dose of NaB twice a day had no effect in patients with CD or UC^17^. However, a unicentric study of newly diagnosed pediatric IBD patients did report beneficial effects of butyrate (150 mg NaB for 2 months), but predominantly in patients with mild disease^18^. Furthermore, a study of adult IBD patients attributed the positive response to butyrate to microbiome composition, namely a low Firmicutes/Bacteroidota ratio^19^. Outside the scope of IBD, ongoing and planned trials aim to test the effects of butyrate supplementation in obesity^20^ and type 2 diabetes^20,21^ and general gut health^22^. Thus, we need to better understand how SCFAs are taken up and used under both normal and inflammatory conditions, to also better identify patients who would benefit from such interventions.

In preclinical studies, mainly in chemically induced IBD mouse models, butyrate supplementation almost always rescues disease phenotypes. A review of butyrate in IBD across various delivery strategies tabulated nineteen murine studies^13^. Only one reported that a 150 mM dose of sodium butyrate did not improve histologic scores in DSS-colitis ^23^. In mouse and rat models of dextran sulfate sodium (DSS), trinitrobenzene sulfonic acid (TNBS)^24^, or Piroxicam-induced colitis^25^, up to 200 µM NaB given orally reduced inflammation, prevented weight loss and lowered pathology scores. This effect was also observed for butyrate enemas^26,27^ and butyrogenic flaxseed derivatives^28^. The differences in findings between rodent and human studies on the benefits of butyrate for gut health likely stem from the animal models used and the more complex nature of IBD in humans. In humans, numerous genetic susceptibilities^29–31^ and environmental factors^32^ can influence both the development of the disease and the response to treatments^33–35^.

In addition to SCFA fluctuations, flagellins are another epicentre of dysregulated immunity in CD but not in UC. Various studies report increased serum levels of anti-flagellin immunoglobulin G1/G2 (IgG1/IgG2) and increased populations of T helper 1 (Th1) cells^36–39^. All of these studies show that immune responses specifically target flagellins from the commensal class *Lachnospiraceae*, leading to a reduction in their abundance. The target epitope for binding to flagellin is the “hinge-region” which lies between the D0 and D1 domains of flagellin^40^. Interestingly, the flagellins from the *Lachnospiraceae* family are largely known to be “silent”, meaning that they can be bound (“recognised”) by Toll-like receptor 5 (TLR5), but do not elicit a meaningful inflammatory immune response^41,42^. A recent study proposes that in IBD, decreases in both flagellome diversity and the silent/stimulatory flagellin ratio might contribute to the development of anti-flagellin antibody repertoires observed in CD patients^43^. More broadly, metagenomic analysis of 140,000 strain genotypes from IBD patients has pointed towards evolutionary adaptation of IBD-associated bacterial lineages to disease states^44^. Changes in the flagellum operon are one such IBD-associated trait associated with the microbiome “ecotype” associated with disease. In addition to *Lachnospiraceae,* we have recently observed this in metagenomic analyses of IBD patient cohorts, in which we identify disease-associated strain- and species-specific *Desulfovibrio* functional traits, including the presence of flagellin genes.^45^

Flagellins are recognised by TLR5 in both humans and mice. In mice, TLR5 is expressed by Paneth cells^46^ and several dendritic cell types^47,48^. TLR5 activation is associated with increased tolerance, recruitment of barrier-supportive macrophages, and improved barrier function^48,49^. It is thought that the increased immune response to flagellin in CD patients reflects dysregulated immunity.

In this study, we asked how much of these CD features can be ameliorated by exogenous butyrate in a nonchemically induced IBD mouse model. We used a genetic model of terminal ileal inflammation caused by loss of the X-linked inhibitor of apoptosis (XIAP) gene. In humans, loss of *XIAP* is a genetic cause of very early-onset IBD^50–52^. In a previous study, we observed spontaneous inflammation in a microbiome-dependent manner^53^. Mechanistically, inflammation in this model is driven by TLR5-mediated dysfunction of Paneth cells, associated with dysbiosis and reduced butyrate levels. Here, we take advantage of germ-free mice and, using colonisation experiments, recapitulate many features of CD, including dysbiosis and a drop in the SCFA butyrate. With metagenomic sequencing, we describe the expansion of flagellated commensal bacteria, including *Lachnospiraceae* and *Desulfovibrio* sp. We describe a *Desulfovibrio* sp. with a unique motilome and metabolic profile adapted to the inflammatory environment of the *Xiap^-/-^* host. In addition, we identify that several mucosal dendritic and macrophage populations in the *Xiap^-/-^* host down-regulate *Tlr5*. We examine the impact of butyrate supplementation on this environment and observe a muted response with discrete changes in the metagenome and immune response of the XIAP-deficient host. This study thus examines the impact of butyrate supplementation in a unique model of CD and highlights how both host genetics and the microbial ecotype can limit its therapeutic efficacy. We postulated that the loss in TLR5 expression and thus function was underlying the observed dysbiosis and was potentially related to changes in flagellated commensals. These spontaneous phenotypes were observed in mice housed in a conventional facility.

## Results

### Passive colonisation of germ-free XIAP-deficient mice recapitulates microbial dysbiosis and SCFA imbalance

We thus aimed to observe the development of these phenotypes in a more controlled manner and colonised germ-free (GF) wild-type (WT) and XIAP-deficient (*Xiap-/-*) mice by “passive colonisation”. Here, the microbial community is allowed to assemble over time after the mice were removed from GF conditions. This method has been described to allow complete colonisation and formation of microbiome community structures very similar to those observed in communities that assemble after oral gavage^54^. Community formation, however, requires 4 weeks to stabilise. We chose this method for two reasons: first, to avoid the strong inflammatory signals induced by sudden colonisation via oral gavage in *Xiap^-/-^* mice that could directly cause tissue damage and impair microbial community formation. Second, the slow colonisation process we hypothesised would allow us to observe the dynamics of microbiome assembly in the *Xiap^-/-^* host and discern the sequence of events leading to dysbiosis.

We thus performed 16S rRNA sequencing of WT and *Xiap^-/-^* mice on days 5, 8, 14, and 30 after removal from GF conditions (Figure 1A). Analyses of microbial diversity indicated that initial colonisation of both genotypes was comparable (Figure 1B, C). Alpha- and beta-diversity plots showed no significant changes in microbiome composition between genotypes. Deeper analysis, however, revealed that on day 30 after colonisation, there was a reduction in the relative abundance of the *Muribaculum* genus, preceded by a modest increase in *Lactobacillus* (Figure 1D and E).

**Figure 1:**
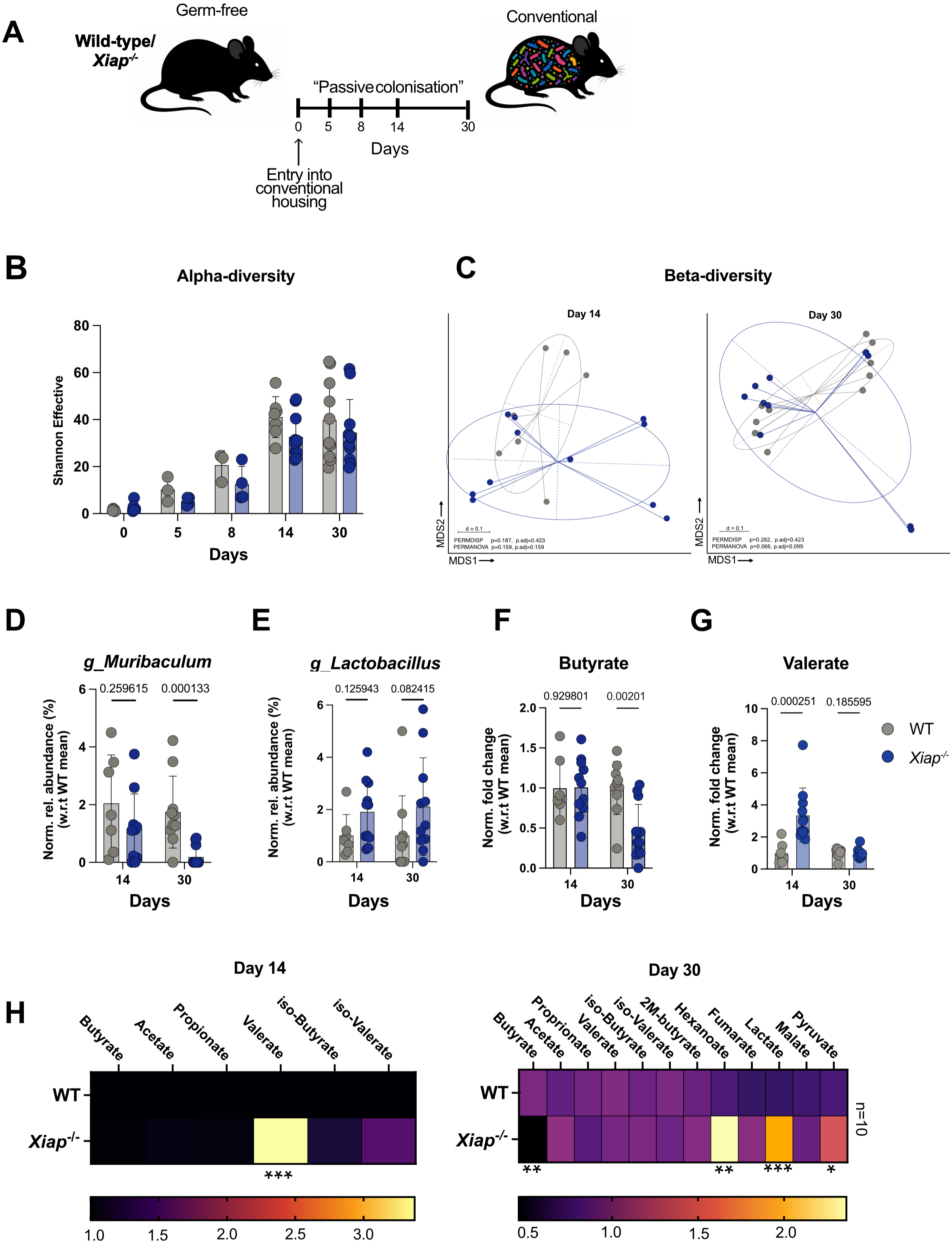
Microbiome and metabolome analysis of passively colonised germ-free mice (A) Depiction of the colonisation protocol. 6–8-week-old germ-free Wild-type (WT) or *Xiap^-/-^* mice were transferred to a conventional mouse room and passively colonised via spent bedding. (B) Alpha-diversity (Shannon effective) of the caecal content from passively colonised mice at indicated time points. (C) Beta-diversity for day 14 and day 30 using MDS (PERMANOVA p.adj=0.159). Normalised relative abundance of (D) genus Muribaculum and (E)Lactobacillus. Normalised fold change of (F) Butyrate and (G) Valerate from day 14 and day 30 measured using semi-targeted LC/MS. (H) Normalised fold of change of other SCFA’s from day 14 (left) and day 30 (right). Normalisation was done with the mean of the respective wild-types, from two independent colonisation experiments. Mann-Whitney tests were used for panels D–H.

An important phenotype we previously reported in *Xiap^-/-^* mice with spontaneous ileal inflammation was a reduction in the SCFA butyrate compared to WT mice^53^. We thus measured the SCFA concentration in the caecal content of the colonised mice on days 14 and 30 using LC-MS/MS. Interestingly, a reduction in butyrate was observed on day 30 but was not evident on day 14 (Figure 1F), whereas valerate increased on day 14 (Figure 1G). Furthermore, the reduction in butyrate was associated with significant increases in hexanoate, lactate, and pyruvate on day 30 (Figure 1H). Together, these data suggest that the dysbiosis observed in *Xiap^-/-^* mice evolves through interactions with the *Xiap*-deficient host, as it takes more than 2 weeks to become visible at the microbial and SCFA levels.

### Dysbiosis in *Xiap^-/-^* mice is associated with an expansion of bacterial flagellar genes

Our hypothesis, based on previous work showing a loss of TLR5 function in *Xiap^-/-^* mice, was that TLR5 ligands (flagellins)triggered inflammation^53,55^. We thus performed metagenomic sequencing to obtain a deeper look at the species and functional microbiome level, to determine whether dysbiosis in *Xiap^-/-^* was associated with changes in flagellin and the types of flagellins encoded by the microbiome.

Flagellar genes made up 0.36% of the total gene abundance in *Xiap^-/-^* mice and 0.28% in WT mice, a 1.30- fold increase (Mann-Whitney p = 0.013) (Figure 2A). This fold change in abundance, specific to flagellar genes and was greater than that observed for any of the 200 randomly selected gene sets of equal size (median fold change 1.00, 5th–95th percentiles 0.96–1.04, Figure 2B).All parts of the flagellum increased together in *Xiap^-/-^* mice, including the motor and export apparatus, and 27 of 31 detected genes passed FDR < 0.05 (Figure 2C). This pattern indicates an increased abundance of flagellated bacteria in *Xiap^-/-^* mice. The increase in flagellar genes was observed across many species (Figure 2D) , but followed taxonomic boundaries: 43 of 57 Bacillota_A species (75%) were higher in *Xiap^-/-^* mice, compared with 13 of 37 Bacteroidota species (35%) (Figure S1A). The main flagellar gene carriers were *COE1 sp002358575* (25% of community flagellin), *Eubacterium_J sp910574915* (23%) and *Desulfovibrio* sp*009773975* (16%)(Figure 2E). Among these three species, *Desulfovibrio* sp009773975 showed the largest increase in flagellin abundance in *Xiap^-/-^*

**Figure 2:**
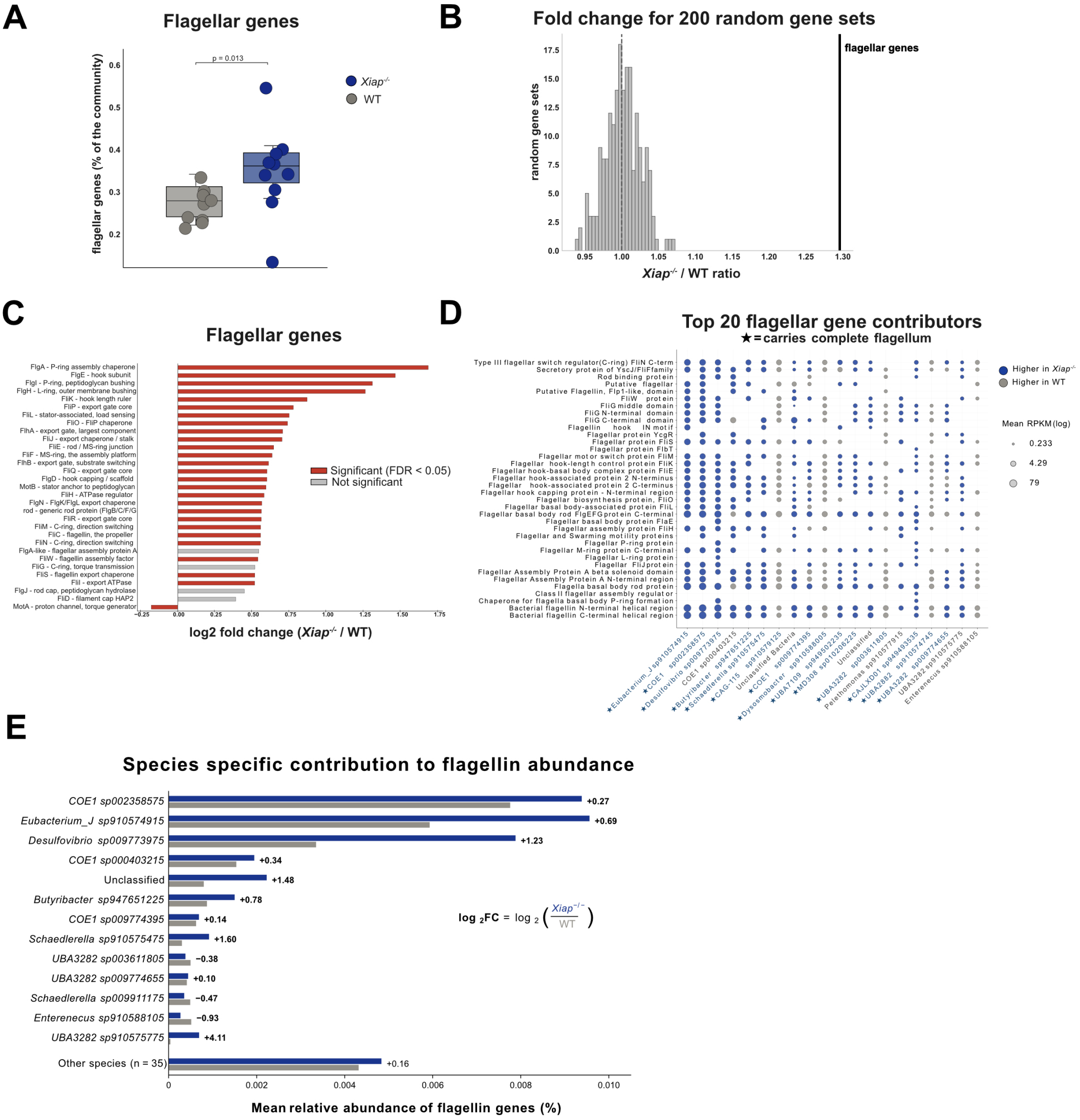
Dysbiosis in *Xiap^-/-^* mice is associated with an expansion of flagellated commensal bacteria (A)Metagenomic sequencing showing flagellar genes as a percentage of the community gene abundance per mouse grouped by genotype. (B) Fold change (*Xiap^-/-^*/WT) of 200 randomly selected gene sets of the same size, with the observed flagellar fold change marked in black. (C) Fold change of Pfam-annotated flagellar apparatus genes in *Xiap^-/-^* mice compared to WT mice (D) Top 20 bacterial species contributing to the increased flagellar gene abundance. Dot size indicates mean gene abundance, and colour indicates genotype with higher abundance. Star-marked species possess complete core components of the flagellar apparatus. (E) Species ranked by mean flagellin gene abundance across both genotypes. Numbers indicate log2-fold changes in abundance between Xiap and WT mice. Species contributing <1% were grouped as others. Mann-Whitney tests were used for A, C, and D with an FDR cutoff of 0.05 where specified.

### *Desulfovibrio* sp009773975 stands out by its metabolic capacities

The bacterial species that separated *Xiap^-/-^* from wild-type mice, *Desulfovibrio* sp009773975, is known only from metagenomes.Given the substantial contribution of *Desulfovibrio* sp009773975 to community flagellin gene abundance, we further characterised it using a strain-resolved reference database of Desulfovibrio genomes^45^ . This database contains 2,658 *Desulfovibrio* genomes and Metagenome-Assembled Genomes (MAGs) from 174 studies across 90 disease phenotypes and 32 countries. To improve the representation of mouse-associated *Desulfovibrio* species, we expanded the genome collection with 209 additional genomes of previously unrepresented species identified in GTDB release 226 (www.gtdb.ecogenomic.org/stats/r226). Following quality filtering and dereplication, the expanded database comprised 2,023 strain-representative genomes (see Methods, Supplementary Table 4), comprising 78 species and 49 mouse-derived genomes (Figure 3A).

**Figure 3:**
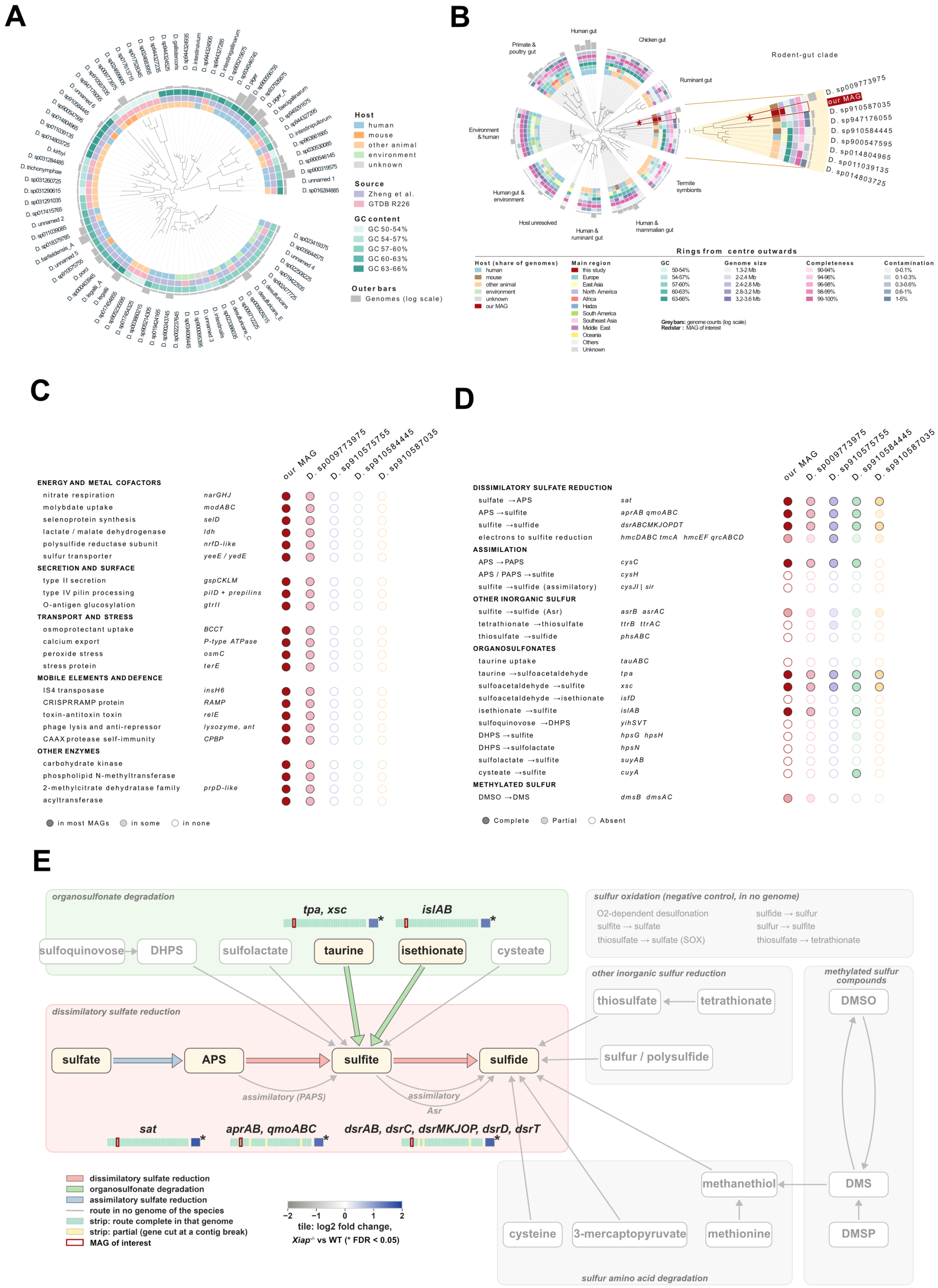
*Desulfovibrio* sp009773975 is a mouse-restricted species of the rodent-gut clade, well adapted to an inflammatory environment (A) Phylogenetic diversity of the 78 species (representatives of 2,023 genomes) with one tip per species. Rings, from inner to outer: predominant host, genome source (Zheng et al. or added from GTDB) and GC content. Outer grey bars show the number of genomes per species (on log scale). (B) Phylogenetic placement of Desulfovibrio sp009773975 MAG recovered from this study (red star) within rodent-gut clade. The expanded subtree shows closely related species. Rings indicate, from inner to outer: host distribution, predominant geographical region, GC content, genome size, completeness and contamination. Outer grey bars show the number of reference genomes per species. (C) Functions unique to the species of the MAG of interest compared with three other mouse-associated species. Filled, lightly shaded and empty circles indicate functions detected in most, some or none of the reference genomes, respectively. (D) Sulfur metabolism reactions and their associated genes in the MAG of interest and the four mouse-associated species. Filled, lightly shaded and empty circles indicate complete, partial and absent gene sets, respectively. Undetected genes are indicated in grey. (E) Strain-level sulfur pathways within the species. Beside each pathway are the genes our MAG of interest uses. Strips indicate pathway completeness across phylogenetically ordered genomes, with the MAG recovered in this study outlined in red. Adjacent tiles indicate log₂ fold changes in gene abundance (*Xiap*⁻/⁻ versus WT). Grey arrows indicate undetected pathways. *FDR-adjusted P* < 0.05.

Consistent with its initial taxonomic annotation, our MAG clustered with *Desulfovibrio* sp009773975 reference genomes (using GTDB-Tk v2.4.1, 99.44% ANI with species representative) within a predominantly rodent gut-associated clade (Figure 3B). All 34 database genomes of *Desulfovibrio* sp009773975 came from mice, as did our MAG. Of the 45 reference genomes representing the nine species within this clade, 40 originated from mice, and only one species was represented by a genome recovered from a human sample.. The closely related species, *Desulfovibrio* sp910587035, is also mouse-restricted.

Within the murine clade, Desulfovibrio sp009773975 is the largest [44.1]species (present in 34 of the 49 mouse genomes), has the lowest GC content (52%), and has the largest genome (median 2.63 Mb). Gene content clearly separates the four mouse-associated species:with genomes of the same species sharing a median of 59-76% of their gene families, compared with 31-47% between species (Figure S1C). Our MAG shares 71% of its gene families with other genomes of *Desulfovibrio* sp009773975 and 35-40% with genomes of the other three species, consistent with the gene content of its species.

To identify functions specific to *Desulfovibrio* sp009773975, we looked at gene families present in at least 80% of reference database genomes for the species and absent in the other three mouse-associated species.These gene families represented 22 predicted functions, all of which were identified in our MAG (Figure 3C). These included genes involved in nitrate respiration (narGHJ), molybdate uptake (modABC), type II secretion, type IV pilin processing, selenoprotein synthesis and O-antigen glucosylation, as well as several mobile element and defence functions. Nitrate respiration is particularly notable as it may allow this organism to use nitrate as an alternative electron acceptor other than sulfate. This is particularly relevant in an inflamed gut, where host-derived nitrate is elevated^56,57^ and is a known inflammation-associated engraftment mechanisms for other bacteria^58^.

## *Desulfovibrio* sp009773975 encodes pathways for sulfide production from taurine and isethionate

Members of the genus *Desulfovibrio* can produce hydrogen sulfide from various substrates. Comparative analysis of sulfur metabolism across the four-mouse associated *Desulfovibrio* species revealed differences in their capacity to to utilise organosulfonates metabolic pathways (Figure 3D). *Desulfovibrio* sp009773975 encoded the core machinery for dissimilatory sulfate reduction, although the complement of associated electron-transfer genes varied among the four species. While genes involved in taurine degradation were identified in all four species, those involved in isethionate degradation (*islAB*) were detected only in *Desulfovibrio* sp009773975 and *Desulfovibrio* sp910584445.

Our MAG encoded the complete pathway for dissimilatory sulfate reduction, comprising sulfate activation, reduction of activated sulfate to sulfite and subsequent reduction of sulfite to sulfide, as well as two organosulfonate degradation pathways converting taurine and isethionate to sulfite (Figure 3E).Notably, none of the 35 Desulfovibrio sp009773975 genomes carries a recognisable sulfate transporter. This may reflect incomplete annotation of sulfate transporters. However, all 35 genomes encoded pathways for converting taurine and isethionate to sulfite, leading us to hypothesise that these alternative sulfur sources could support hydrogen sulfide production without requiring sulfate uptake. Genes involved in all five sulfur routes for the species were significantly more abundant higher in *Xiap^-/-^* mice (1.31 to 1.72; adjusted p = 0.016). What distinguishes *Desulfovibrio* sp009773975 from human *Desulfovibrio* is therefore not how it makes sulfide but what it makes it from. Both routes it carries start from bile-derived substrates: taurine, released by bacterial bile salt hydrolases, and isethionate, a taurine metabolite generated by other gut anaerobes. This lineage can consume isethionate but, because it lacks *isfD*, it cannot produce it. Together, the preference for host-derived sulfide and nitrate metabolism suggests that this organism is well adapted to an inflamed intestinal environment.

### *Desulfovibrio sp009773975* exhibits extensive flagellin diversity

Since *Desulfovibrio* sp009773975 contributed substantially to community flagellin gene abundance, which can be recognised by the host via TLR5, and was found as a genotype-associated taxon, we next examined its flagellin genes in detail. We first assessed whether our MAG encoded the machinery required for flagellar assembly. While the MSP-based analysis provided a species-level overview of flagellar gene content, we examined our MAG to assess whether the genes required for flagellar assembly were present within the same reconstructed genome. Of the 39 flagellar genes examined, 38 were detected, with only the flagellar chaperone *fliT* undetected (Figure S2A).

We identified 15 distinct flagellin loci (F1-F15) within the genome of *Desulfovibrio sp009773975,* each containing both N-terminal and C-terminal flagellin domains. Two of these loci, specifically F11 and F15, were excluded from downstream analysis due to a persistent frameshift and a disruptive insertion, respectively. F12 locus demonstrated variation in the length of a guanine homopolymer tract, with eight guanines predicted to yield a full-length flagellin and nine resulting in a premature stop codon (Figure S2B). The identification of both alleles in the murine population indicates potential phase variation at this genetic locus, suggesting an adaptive mechanism that could influence flagellin expression and, consequently, the microbiome’s interaction with the immune system. Among the 13 remaining flagellin genes, we observed a discernible increase in mean abundance in the Xiap⁻/⁻ mouse model compared with wild-type (WT) mice, with 12 of these showing statistical significance (two-sided Mann–Whitney *U* test with Benjamini–Hochberg correction, FDR < 0.05; Figure 4A). The consistent increase across flagellin genes can likely be attributed to the increased relative abundance of *Desulfovibrio* sp009773975 in the *Xiap*⁻/⁻ mice cohort.

**Figure 4:**
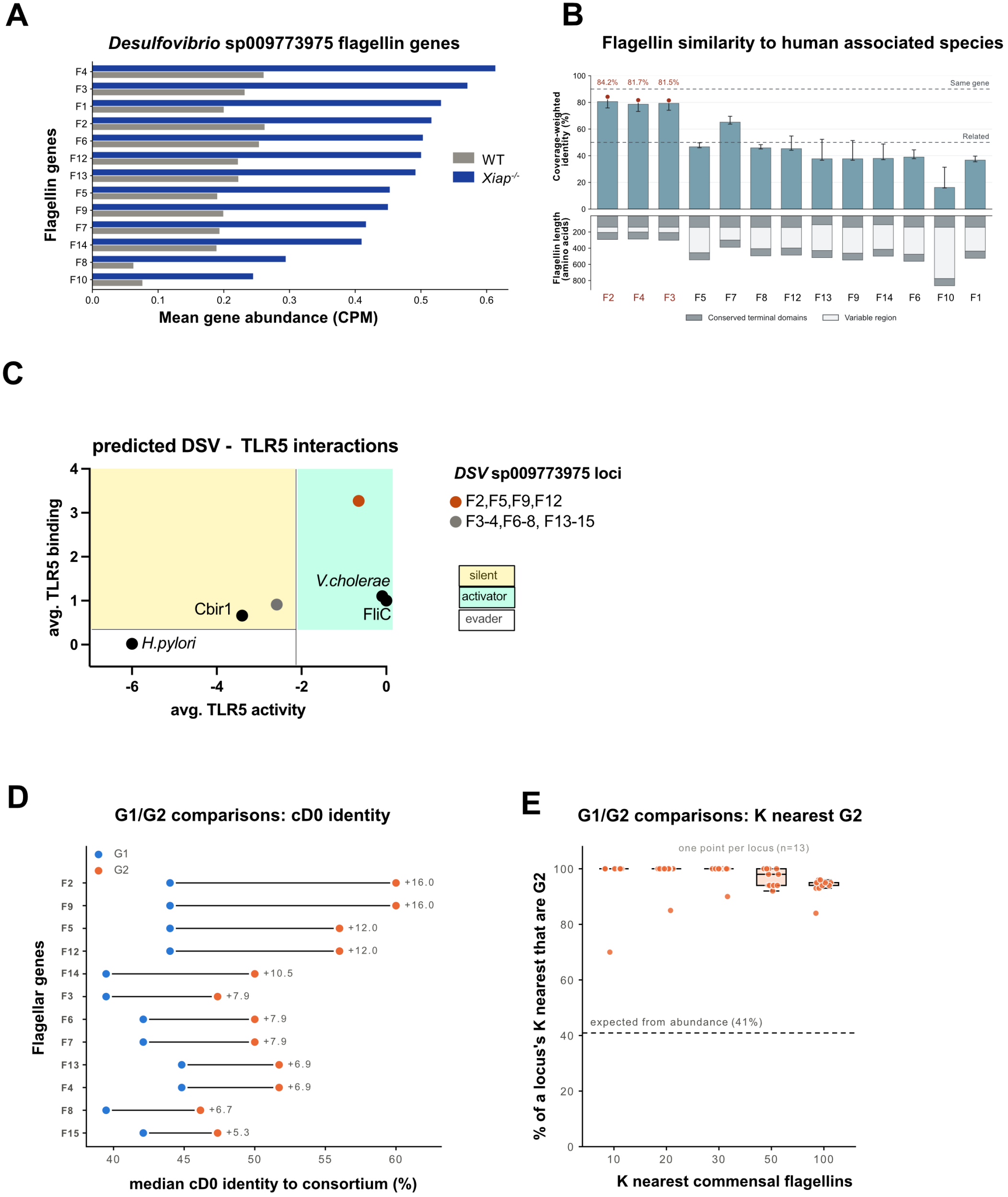
**Desulfovibrio sp009773975 carries a complete flagellar system**(A)Mean abundance of 13 flagellin genes of *Desulfovibrio* sp009773975 in WT (grey, *n* = 9) and *Xiap*⁻/⁻ (blue, *n* = 10) mice, expressed as gene coverage per million reads (CPM). (B) **Top:** Amino-acid identity of each flagellin gene of our MAG to its best match in human-derived species. bars represent the median coverage-weighted amino acid identity of the closest matches across species, with error bars indicating the minimum and maximum values. Red dots and percentages highlight the highest species-level similarities observed for F2, F4 and F3. Dashed lines indicate the thresholds for related genes (50%) and the same gene (90%). **Bottom:** bars represent the length of each flagellin in amino acids, with conserved N- and C-terminal domains shown in dark grey and the intervening variable region in light grey. (C) Classification of *Desulfovibrio sp. 9773975* flagellins as TLR5-silent or TLR5-activating, based on amino-acid identity of the C-terminal D0 domain (cD0) to reference sequences from Clasen et al.^2^. (D) Median cD0 amino-acid identity of each *Desulfovibrio* sp. 9773975 flagellin locus to G1 (blue) and G2 (orange) commensal flagellins, following the G1/G2 classification of Duck et al. Each row is one locus, and the number beside it is the G2-G1 difference in percentage points. Every locus is closer to G2 than to G1. (E) For each locus, the percentage of its K nearest commensal flagellins that belong to G2, at K = 10, 20, 30, 50 and 100. One point per locus (n = 13). Boxes show the median and interquartile range across loci, and whiskers the full range. The dashed line marks the G2 share of the reference set (41%; 153 G2 of 374 flagellins), the value expected if neighbours were drawn at random. Loci are scored independently at each depth, and the depths are nested (thus points are not independent, and no significance test is required).

Across the 2,023 Desulfovibrio reference genomes representing 78 species, *Desulfovibrio* sp009773975 had the highest average number of complete flagellin genes per genome(average 9, maximum 13 Figure S2C).t. Notably, all nine genomes carrying more than ten complete flagellin genes belonged to this species. Higher flagellin gene copy numbers were predominantly observed among members of the rodent and chicken gut clades, whereas members of the human gut clade generally carried fewer flagellin genes. An expanded flagellin repertoire may be a feature of animal-associated rather than human-associated *Desulfovibrio*.

The flagellins of *Desulfovibrio* sp009773975 are also distinctive in their amino acid sequences. We compared each of our 13 flagellin genes across flagellins from 33 human-associated *Desulfovibrio* reference species , None of the human-associated species reached an average sequence similarity of 90% to any of our flagellins. (Figure 4B). The highest average similarity was 84.2% for F2 in *D. legallii_*A. Additionally, F3 showed equally high similarity to flagellins from *D. legallii_A* and *D.* unnamed 6 (81.5%), whereas F4 was most similar to a flagellin from *D. porci* (81.7%). Sequence similarity was largely confined to the conserved terminal domains, whereas the variable, surface-exposed domains, which are usually targeted by antibodies, have no counterpart in human Desulfovibrio. This has implications for working with antibodies derived against human-derived species, as this data suggests limited cross-over with murine-derived sequences.

### Flagellins upregulated in *Xiap^-/-^* mice resemble the colitogenic TLR5 activator class

Flagellins were long assumed to activate TLR5 to a similar degree, with evasion regarded as a pathogen-specific adaptation. A recent study, however, classified 122 gut flagellins as activators, silent agonists, or evaders based on *in vitro* TLR5 binding and activation studies^41^. We therefore asked the question: What is the theoretical TLR5 activation capability of *Desulfovibrio* sp009773975? We characterised the flagellins encoded by *Desulfovibrio* sp009773975 *in silico* by finding the closest flagellin from this study as a proxy (Figure S2D). There is consensus in the field that cD0 of the flagellin (not the nD0 or the complete D1 region) is a principal determinant of the magnitude of TLR5 signalling; thus, our comparisons are restricted to this region. Throughout, cD0 was defined by homology to the *Salmonella typhimurium* FliC. Of the 14 loci, F1 and F10, which do not possess an intact cD0 region and were excluded from further analysis. Compared with these references, the best-hit amino acid identity across the cD0 region ranged from 51.3% to 60.0%. Although seemingly low, it is well within the expected results, since the query *Desulfovibrio* belongs to the phylum Thermodesulfobacteriota and the references are predominantly Bacillota. Across all 12 loci, the two closest references came from the same four sequences (*Listeria monocytogenes, Flavonifractor plautii, COE1_*sp001916965 *and AM07_15_*sp003477405; Figure S2E). This convergence to 4 species from 122 references suggests real similarity rather than noise. Assigning the TLR5 activation potential of the top match to each locus, flagellins F2, F5, F9 and F12 grouped with activators, and F3, F4, F6, F7, F8, F13, F14, F15 with silent flagellins (Figure 4C). The grouping of the “switchable” F12 with activators is an interesting observation. It is worth noting that this is only a theoretical estimate, dependent entirely on the reference set, and would differ if more data were available on TLR5 activation in phyla closer to Thermodesulfobacteriota. The actual activation of TLR5 must be tested experimentally. In addition, the approach cannot identify evaders, because TLR5 binding is determined by the D1 region, which this pipeline does not include.

Another study classified predominantly gut commensal bacteria (Clostridia) by their ability to elicit a tolerogenic (G1) or colitogenic (G2) response upon colonisation of mice in the DSS-colitis model^59^. Since the grouping in this study is also based on the D0 domain, we asked if we could assign the *Desulfovibrio* sp009773975 sequences to G1/G2 by aligning them to the references used in this study (Figure S2D). We went a step further by using only the cD0 (modelled after *S. typhimurium* FliC), as done previously^41^. Against the flagellins in this G1/G2 consortium, every *Desulfovibrio* sp00*9773975* locus was closer to G2 than to G1 in cD0 identity (median +8.05 points; Figure 4D), and 98% of the ten nearest consortium flagellins per locus were G2 against an expectation of 41% (Figure 4E). The preference held while looking at 10-100 neighbours (95% at K=100) and across both published D1/D0 boundaries. Maximum identity to any G1/G2 consortium flagellin was 72.0%. A higher identity compared to the silent/activator references could be due to inclusion of certain non-commensal / non-Lachnospiraceae members in the G1/G2 reference, such as *L. monocytogenes* or *S. typhimurium,* etc. A similar limitation to the silent/activator pipeline applies where the grouping is largely dependent on the reference and may not reflect experimental outcomes. However, the colitogenic potential of *Desulfovibrio* is already known, so the predicted direction is consistent with published phenotypes^45^.

In summary, *Desulfovibrio* sp009773975 encodes an unusually high number of flagellin genes, comprising a mixture of predicted silent agonists and predicted activators, with the set as a whole more closely resembling colitogenic than tolerogenic flagellins. The expansion of this strain was associated with dysbiosis and reduced butyrate levels in *Xiap^-/-^* mice.

## Treatment with butyrate modulates functional microbial profiles

As we observed a drop in the SCFA butyrate in the *Xiap^-/-^* mice, we wondered how the microbial community and the host would respond to exogenous butyrate as a potential therapeutic intervention. We used butyrate-conjugated micelles (ButM), which have been shown to deliver butyrate to the terminal ileum and colon in mice^60^. Germ-free WT and *Xiap^-/-^* mice were colonised as before and were treated with ButM twice daily for two weeks (Figure 5A). A significant increase in butyrate in WT mice could be observed, but not in the *Xiap^-/-^* mice (Figure 5B). 16S and metagenomic sequencing of the microbiome revealed significant changes in beta diversity. (Figures 5C and S3A, B).

**Figure 5.**
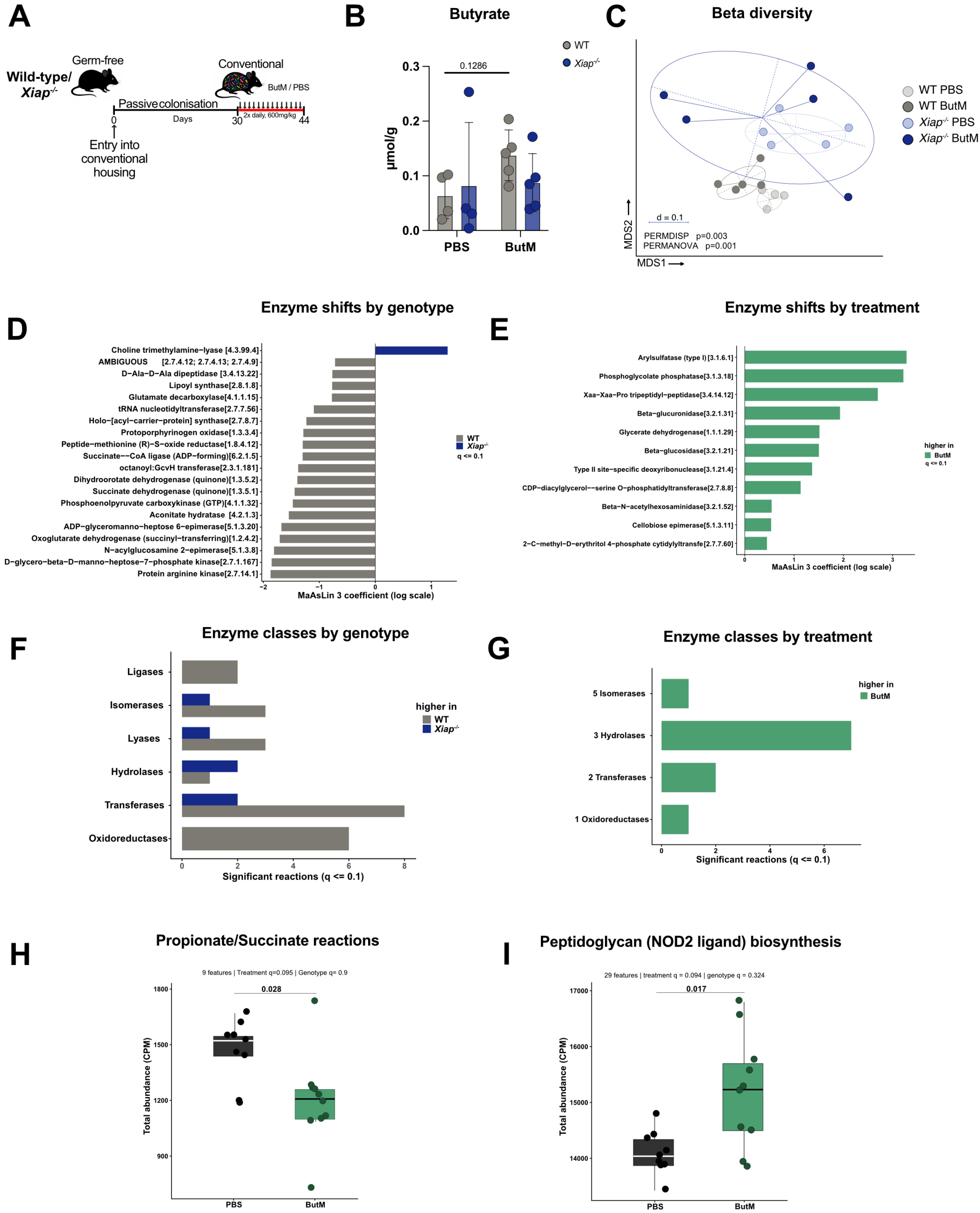
Treatment with butyrate modulates functional microbial profiles. (A)Overview of the butyrate treatment experiment. Germ-free WT and *Xiap^⁻/⁻^* mice were passively colonised, and 30 days after colonisation, mice received either ButM (600 mg/kg per dose) or PBS by oral gavage, twice daily for 14 days. (B) Butyrate levels in the ileum as measured by semi-targeted mass spectrometry. (C) Beta-diversity (MDS) analysis from 16S rRNA sequencing (V3-V4) of the caecal content. (D)–(G) Functional analysis of metagenomic data from the same caecal contents, processed with the MetaGEAR pipeline and tested with MaAsLin3. The 20 enzyme classes most strongly associated with genotype and with treatment are shown. (H) Propionate/Succinate reactions (9 features) and also (I) Peptidoglycan synthesis (29 features) are affected by treatment but not by genotype. Statistics: (B) Two-way ANOVA, (C) PERMANOVA, (D)-(I) Wald test with BH-FDR in MaAsLin3

A deeper look at the metagenomes, however, revealed a modest increase in the genus *Muribaculum* (Figure S3C), due to a significant increase in *Muribaculum intestinale* (Figure S3D). This *Muribaculum* species was not originally depleted in *Xiap^-/-^* mice and thus its expansion does not reflect a restoration of the *Muribaculum* genus in *Xiap^-/-^* mice. Metagenomic sequencing revealed no further changes in relative abundance of bacterial strains in both mouse genotypes, indicating that the increase in butyrate did not alter the general microbial community structure in either genotype (Figure S3E-H).

Interestingly, however, metagenomic functional profiling revealed that butyrate did change microbial functional profiles (Figure 5D-G). 19 of the 20 significant genotype-associated reactions were more abundant in WT mice and were distributed across all enzyme classes (Fig. 5D). This is more consistent with the loss of a dominant taxon than with a switch to new functions. Among the reactions increased in butyrate-treated WT mice were four TCA-cycle enzymes together with both enzymes of lipoate synthesis, the cofactor that 2-oxoglutarate dehydrogenase (OGDH) requires, as well as methionine sulfoxide reductase B and glutamate decarboxylase. This points to a butyrate-driven increase in energy metabolism in the microbiome of WT mice, which did not occur in the *Xiap^-/-^* mice. The only significantly higher in *Xiap^-/-^* mice was choline trimethylamine-lyase (CutC, coefficient 12+1.29), which produces trimethylamine (TMA), the toxic precursor of trimethylamine N-oxide (TMAO) involved in cardiovascular pathology^61^.

All 11 treatment-associated reactions showed increase abundance with butyrate (Figure 5E). The largest effects were arylsulfatase (+3.28), tripeptidyl-peptidase (+2.70) and beta-N-acetylhexosaminidase (+0.55), three consecutive steps in the breakdown of mucin: removing sulfate, cutting the protein backbone and removing the O-linked sugars. All 11 reactions increased in both genotypes at similar magnitudes when tested within each genotype. Looking at enzyme classes provided a similar result, with all 6 significantly higher in WT (Figure 5F) of which 4 increased with butyrate treatment (isomerases, hydrolases, transferases and oxidoreductases; Figure 5G). Summing enzymes by metabolic theme gave the same picture, with butyrate, dietary polysaccharide degradation enzymes increased (q = 0.008), as well as host glycan and mucin degradation enzymes (q < 0.001) , two non-overlapping enzyme sets (Figure S3J,K). This only partially correlated with the drop in *Akkermansia* (Figure S3I). Butyrate treatment reduced the relative abundance of propionate/succinate reactions (q = 0.095; Fig.5H), but the effect was stronger in the WT (Figure S3L). Consistent with this, LC-MS/MS showed that butyrate treatment caused a reduction in succinate only in the WT while the *Xiap^-/-^* showed no changes (Fig. S3M). Succinate was originally reduced in *Xiap^-/-^* compared to their WT counterparts, but the WT-specific drop following butyrate treatment made their levels comparable. Propionate levels were unchanged(data not shown). Similarly, biosynthesis of peptidoglycan, which is a NOD2 ligand, increased after treatment (Figure 5I),. Butyrate synthesis genes did not change (data not shown). Taken together, ButM shifted the community capacity towards carbohydrate and mucin degradation in both genotypes.

## Butyrate supplementation fails to restore TLR5-expressing myeloid cells

In addition to examining butyrate-induced changes in the microbiome, we assessed host responses by performing bulk RNA-seq on ileal tissue from ButM- and PBS-treated WT and *Xiap^-/-^* mice. In PBS-treated *Xiap^-/-^* mice, interferon signalling is increased (Figure 6A, B), indicating inflammation is active in these mice. ButM reduced this, even though it remained higher than in WT controls (Figure 6B, C). In both WT and *Xiap^-/-^* mice, ButM increased metabolic pathway activities (Figure 6E-H), indicating that butyrate was potentially being taken up and used for energy metabolism, as observed in colonocytes. In addition to energy metabolism, ButM reduced TNF, IL-6, and IFN signalling pathways in WT mice (Figure 6E, F). Unexpectedly, in *Xiap^-/-^* mice, the response was more muted, with only the interferon pathway being dampened by ButM (Figure 6D, H). These data are consistent with the described capacity of butyrate to reduce inflammatory signalling and its incorporation into mitochondrial metabolism, indicating successful delivery of butyrate by ButM into the ileal tissue in both genotypes. However, the muted response observed in *Xiap^-/-^* mice suggests that host-derived factors impede the complete reversal of inflammatory signals in the XIAP-deficient host.

**Figure 6.**
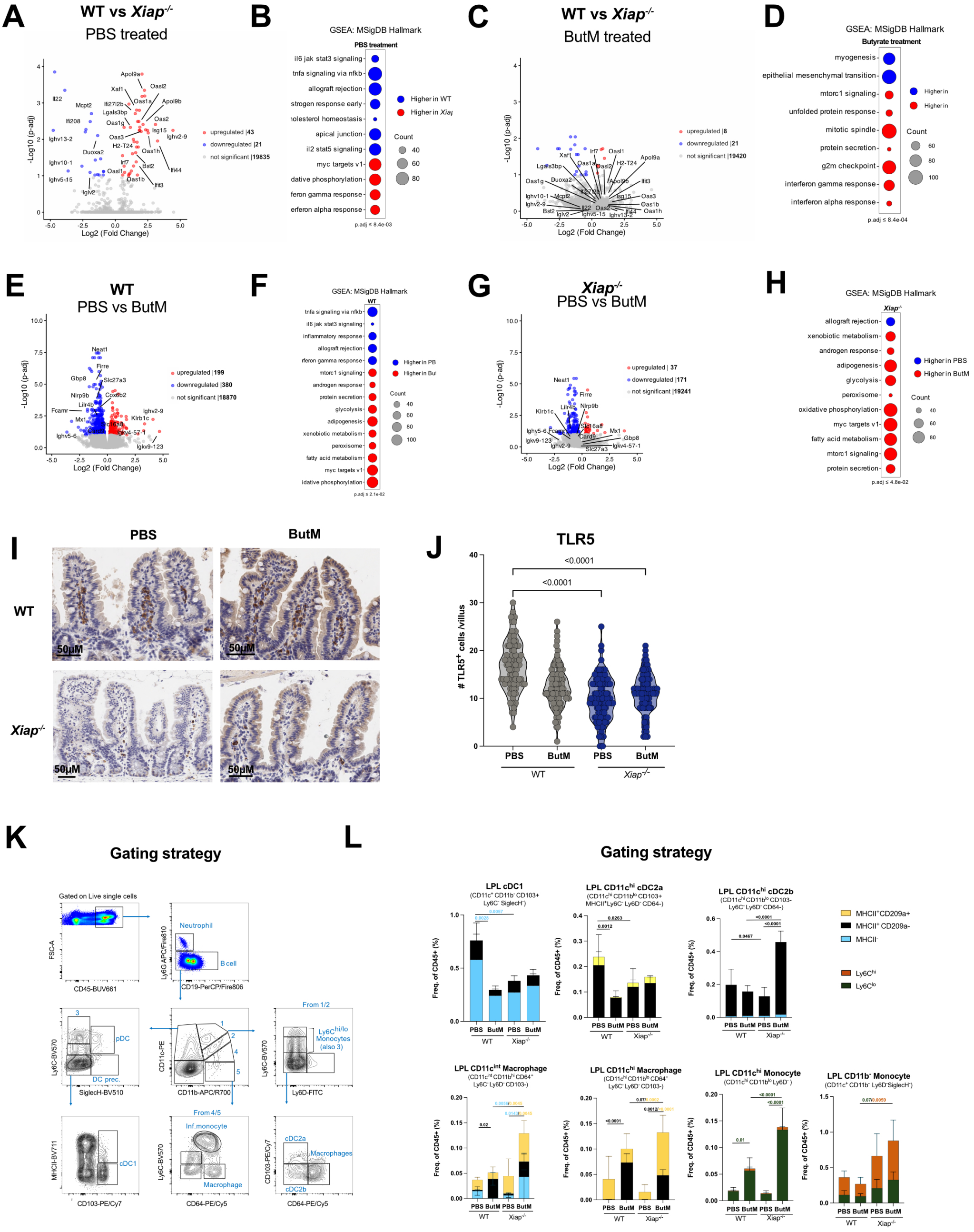
Butyrate supplementation fails to restore TLR5-expressing immune cells. Volcano plots and the corresponding Gene Set Enrichment Analysis using MSigDB Hallmark genes for (A-B) PBS-treated WT and *Xiap^-/-^* mice, (C-D) ButM-treated WT and *Xiap^-/-^* mice, (E-F) PBS vs ButM-treated WT mice, and (G-H) PBS vs ButM-treated *Xiap^-/-^* mice. Data show that *Xiap^-/-^* mice didn’t respond to butyrate like WT mice, but the ISGs signature is almost fully resolved. (I)Immunohistochemical (IHC) staining of TLR5 in ileal tissue from WT and *Xiap^-/-^* after butyrate treatment (J) and its corresponding quantification. (K) Gating strategy to characterise the myeloid cell populations from the IEL and LPL of the ileum. (L) Quantification of DC, macrophage and monocyte populations most affected/unaffected by butyrate treatment. Statistics: cutoffs for Volcano plots, log2.FC >1, p.adj <0.1 ; cutoffs for each GSEA entry p.adj <0.05, highest p.adj of the group displayed on plot ; Kruskal-Wallis test used for quantification of IHC; Two-way ANOVA was used for the immune cells in (L).

We next examined the expression of TLR5, a marker we had previously identified in epithelial cells as reduced and dysfunctional in *Xiap^-/-^* mice^53^. Quantification of IHC staining for TLR5 showed that ButM did not increase TLR5 expression in *Xiap^-/-^* mice (Figure 6I, J). As TLR5 has been observed to be expressed in mucosal CD11b^+^ dendritic cells^48^, we further characterised the myeloid cell compartment of ButM-treated mice. Staining for surface or intracellular TLR5 expression in small intestinal myeloid cells by flow cytometry did not yield detectable signals (data not shown). We therefore searched for surrogate cell-surface markers by screening for co-expressed genes in single-cell RNA-seq data from immune cells in the small intestinal intraepithelial layer (IEL), lamina propria, and mesenteric lymph nodes of WT mice (Figure S4A). *Tlr5* expression was observed in macrophages and type II dendritic cells (cDC2) in both the intraepithelial layer (IEL) and lamina propria (LP) (Figure S4B). Interestingly, in addition to commonly used markers for these cells, we noticed that small intestinal cDC2s also expressed *Cd209a*, a C-type lectin recently proposed to label type III DC (DC3) precursors (Figure S4B). DC3 is a dendritic cell lineage that has been proposed to exhibit higher inflammatory capacity than cDC2^62^. We therefore tested CD209a antibodies (Figure S4E, F) and included them in our flow cytometry panel for myeloid populations (Figure 6K, S4).

In colonised germ-free mice, we could enumerate immune cells only from the lamina propria due to low IEL cell numbers. In the lamina propria, butyrate induced similar changes in both WT and *Xiap^-/-^* mice, such as increases in macrophages and monocytes (Figure 6L). However, in WT mice, butyrate reduced cDC1 and cDC2a, while in *Xiap^-/-^* mice these populations did not change. Interestingly, in *Xiap^-/-^* mice, cDC2b cells doubled in frequency in response to ButM. The marker CD209a was found predominantly on macrophages and monocyte populations in both genotypes and tended to be MHCII^+^ cells, suggesting an activated phenotype with a slightly higher frequency in *Xiap^-/-^* mice. Thus, the responses of myeloid populations to butyrate were varied and could reflect signalling defects in *Xiap^-/-^* mice. As some of the non-responder cell populations are not *Tlr5* expressors (e.g. cDC1), other signalling pathways could be involved in this dysfunctional response to butyrate.

We hypothesised that the signalling defects in *Xiap^-/-^* mice would already drive changes in both the immune and microbial compartments, even in the absence of pathology. We therefore examined WT and *Xiap^-/-^* mice housed in our SPF mouse facility. 16S rRNA gene sequencing showed significant changes in beta diversity but not in alpha diversity (Figure 7A, B). However, on closer inspection, we detected an expansion of *Desulfovibrio* spp. in the *Xiap^-/-^* mice (Figure 7C). This suggested that the host-intrinsic factors that allowed the expansion of these bacteria in colonised germ-free mice were also active in SPF mice. Interestingly, as in the colonised germ-free mice, we also observed by flow cytometry that the frequency of CD209a^+^ cells was higher in *Xiap^-/-^* mice, a phenotype not observed in the interleukin-10 deficient(Il10^-/-^) and *Nod2^-/-^* models of IBD (Figure 7D). These cells were mostly positive for Ly6D and MHCII, but not CD19, CD11b or CD11c (Figure 7E). These could thus be a form of plasmacytoid or transitional dendritic cells, of type III dendritic cells, all cell types associated with strong interferon and inflammatory signalling^62,63^.

**Figure 7.**
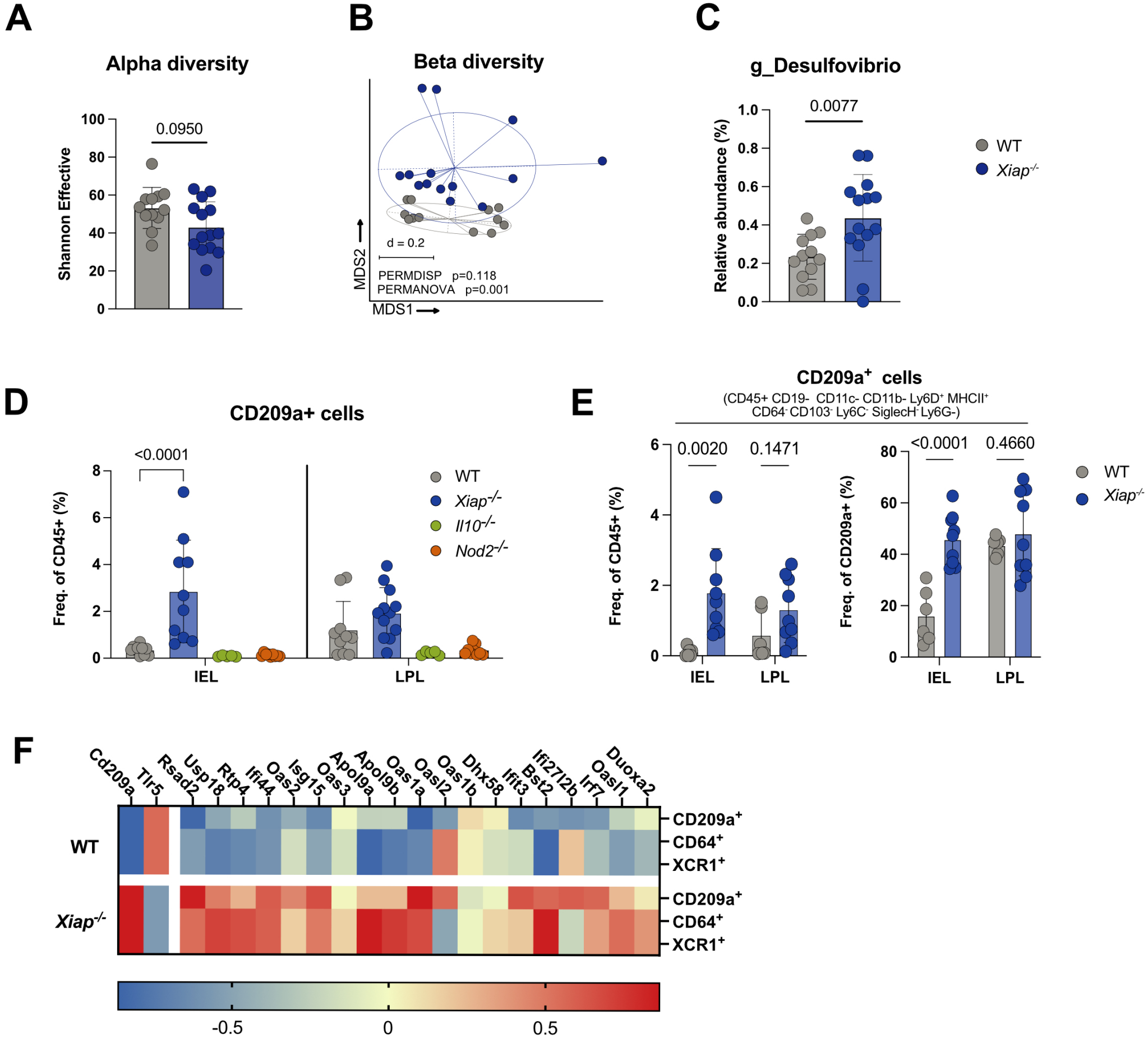
Expansion of dysfunctional CD209a^+^ myeloid cells is a feature of XIAP-deficiency (A-B) Alpha and beta diversity of 16S rRNA gene sequencing from caecal contents of SPF-housed WT and *Xiap*⁻^/^⁻ mice. Community composition differs between genotypes, while richness does not. (C) Relative abundance of the genus *Desulfovibrio* is increased in *Xiap*⁻/⁻ mice. (D) CD209a⁺ myeloid cells are increased in *Xiap*⁻^/^⁻ mice compared with WT and with other IBD models (*Il10*⁻^/^⁻ and *Nod2*⁻^/^⁻), quantified by flow cytometry of the IEL and LPL compartments of the ileum. (E ) CD209a^+^ cells were enriched in the IEL of *Xiap*⁻^/^⁻ mice and are predominantly Ly6D^+^. (F) Bulk RNA sequencing of sorted live CD45⁺, CD64⁺, XCR1⁺ and CD64⁻XCR1⁻CD209a⁺ populations. The interferon-stimulated genes (ISG) identified in Figure 6 are shown. All panels except (B) were tested with Mann-Whitney tests.

We therefore sorted CD209a^+^ and CD64^+^ (macrophages) cells, and XCR1^+^ cells (cDC1) and performed bulk RNA-seq to characterise their functions. Intriguingly, in all three sorted populations, the mRNA expression of *Cd209a* was increased, and *Tlr5* was reduced (Figure 7F), concomitant with increased expression of the interferon response genes identified in the colonised *Xiap^-/-^* mice (Figure 6A). Further characterisation by flow cytometry of myeloid cell populations in the SPF mice revealed as the only significant difference a drop in cDC1 frequencies in the LPL (Figure S5A,B), a phenotype we also observed in the colonised mice (Figure 6L). This finding is unexpected as cDC1 are not *Tlr5* expressors, and their development is not thought to be significantly affected by butyrate^64^.

Together, these data show a dysregulated immune response in *Xiap^-/-^* mice that was not significantly ameliorated by ButM. We trace this to the inability of the XIAP-deficient host to take up butyrate, which led to a muted immune response limited to a reduction in interferon signalling. Successful delivery of butyrate, while increasing microbial energy metabolism, did not correct dysbiosis or restore *Tlr5* expression in myeloid cells. This illustrates that the efficacy of SCFA supplementation in human patients will depend on the host’s ability to take up and utilise the delivered SCFA.

## Discussion

In this study, we have followed up on open questions regarding the roles of flagellins and TLR5 in small intestinal inflammation in XIAP-deficient mice^53^. We now show that XIAP-deficiency enables the expansion of flagellated bacteria, and we observed this in two different models: the passive colonisation of germ-free mice and in mice from our SPF colony that show no signs of pathology. Of specific interest, even in the absence of dysbiosis in SPF mice, we observed an expansion of *Desulfovibrio* sp. in the *Xiap^-/-^* animals. Using metagenomic sequencing, we identified the *Desulfovibrio strain as Desulfovibrio* sp009773975, a bacterium with an unusually high number of flagellin genes and metabolic traits suggesting adaptation to an inflamed host. This fits the recent concept of microbe ecotypes that are either health- or disease-associated^44^. In our case, the genetic loss of XIAP results in a diminished TLR5-mediated immune response, conferring a survival advantage on flagellated microbes.

We have recently shown that in IBD patient cohorts, *Desulfovibrio* spp. exhibit disease-associated functional traits, including flagellin genes^45^. Intriguingly, some of these flagellins induced atypical signalling in epithelial cells, suggesting that canonical TLR5-dependent inflammatory signalling is not the only way these proteins modulate the innate immune system. Another unique feature of *Desulfovibrio* sp009773975 is its ability to use nitrate/nitrite as energy sources. Several studies have shown that in both CD and UC patients, serum nitrate and urinary nitrite levels increase during active inflammatory flares^56,57^. These are both breakdown products of nitric oxide (NO), produced by nitric oxide synthase (iNOS), an antimicrobial whose expression is triggered by the inflammatory cytokines TNF and IFN^53^. This strain thus has all the hallmarks of IBD-associated lineages found in IBD^44^. These strains have a fitness advantage, allowing them to bloom during inflammation and persist even under remission.

Flagellin is the ligand of TLR5 and is the dominant antigen of the adaptive response to the microbiota in CD, where antibodies against bacterial flagellins are an established serological marker and flagellin-reactive T cells are enriched^40,41,65^. The *Desulfovibrio* strain identified here carries more flagellin genes than any other known *Desulfovibrio* genome. An expansion of a *Desulfovibrio* with an unusually large and partly mobile flagellin repertoire is therefore a plausible source of the increased flagellin antigen load in this model. Further computational analysis suggests that these flagellins may trigger more inflammatory immune responses. To formally test this, we would have to isolate the strain and perform TLR5-binding assays on TLR5-reporter cells, as we have done for the human *Desulfovibrio* isolates^45^. This is, however, technically challenging, as *Desulfovibrio* are notoriously difficult to isolate and culture. Furthermore, this strain silences one of its stimulatory flagellins (F12) as it expands in the *Xiap^-/-^* mice. This is indicative of an ecotype that is simultaneously expanding and evading the host immune system, as proposed for human IBD strains^44^.

An interesting observation is that we did not detect an increase in butyrate levels in *Xiap^-/-^* mice treated with ButM. As an increase in butyrate was detectable in WT controls, we do not attribute this to a failure of butyrate delivery or release from the micelles, but rather to biological processes active in *Xiap^-/-^* mice. One potential mechanism underlying the failure of *Xiap^-/-^* mice to accumulate butyrate is increased hydrogen sulfide (H_2_S) production due to the bloom of *Desulfovibrio*. This sulfidogenic bacterium produces H₂S as a metabolic byproduct. H_2_S is known to block β-oxidation in colonocytes by inhibiting acyl-CoA dehydrogenases^66,67^. This thus prevents epithelial cells from metabolising gastorintestinal butyrate even though it is present. Such a mechanism has been recently proposed to also explain Crohn’s disease patients with persistent GI symptoms. These patients show a consistent enrichment of sulfidogenic microbes and sulfur metabolic pathways compared with quiescent CD ^68^. Alternatively, in *Xiap^-/-^* mice, where *Desulfovibrio* was already expanding, ButM increased the community’s capacity to degrade mucin and liberate sulfate, potentially further feeding the sulfidogenic bloom, rather than dampening it. Moreover, we observed an increase in lactate in *Xiap^-/-^* mice, which is the classic electron donor for *Desulfovibrio*, and a further symptom of the loss of lactate-utilising butyrate producers. Thus, cross-feeding from enhanced mucin degradation and lactate availability could also promote the *Desulfovibrio* bloom and further reduce butyrate uptake.

Previous work has shown that, in the absence of XIAP, myeloid cells are sensitised to necroptotic cell death, *in vitro*^69–71^. Thus, we postulated that a reduction in TLR5 in the myeloid cell compartment could be due either to reduced *Tlr5* gene expression or to cell death. As we were able to isolate and sort live myeloid cells in the absence of pathology that had reduced *Tlr5* expression, this argues for a downregulation of the TLR5-mediated immune response, independent of cell death of these cells. TLR5 signalling is important for modulating microbiome composition; thus, a consistent reduction in TLR5 signalling in *Xiap^-/-^* mice could explain the tendency for an expansion of flagellated commensals to develop^48,72^.

Another interesting finding observed in the *Xiap^-/-^* mice was the expansion of a myeloid population expressing CD209a and Ly6D. We are currently unable to assign an identity to these cells; however, functionally, all the myeloid cells we isolated showed high expression of interferon response genes. This is all consistent with an underlying low-grade inflammation in *Xiap^-/-^* mice. Intriguingly, we observed that ButM administration reduced the interferon response in colonised *Xiap^-/-^* mice, suggesting that this approach could help dampen inflammation even with limited uptake.

Finally, in WT mice, ButM successfully delivered butyrate to the terminal ileum and reduced inflammatory signalling in this tissue. The increased uptake of butyrate did not change the bacterial commensal community composition, although we observed signs of altered metabolism and reduced inflammatory signalling. Thus, for CD patient groups capable of taking up this SCFA, delivering butyrate could alleviate inflammation. In conclusion, our findings have implications for the therapeutic use of SCFA supplementation in patients with IBD. Not only do genetic host factors affect therapeutic efficacy, but confounding factors from these patients’ commensal microbial communities do as well. The challenge lies in identifying the factors impeding uptake, which lie in both the microbiome and the genetic factors driving disease, and developing strategies to improve uptake.

## Supporting information

Methodology

---

**Figure S1.**
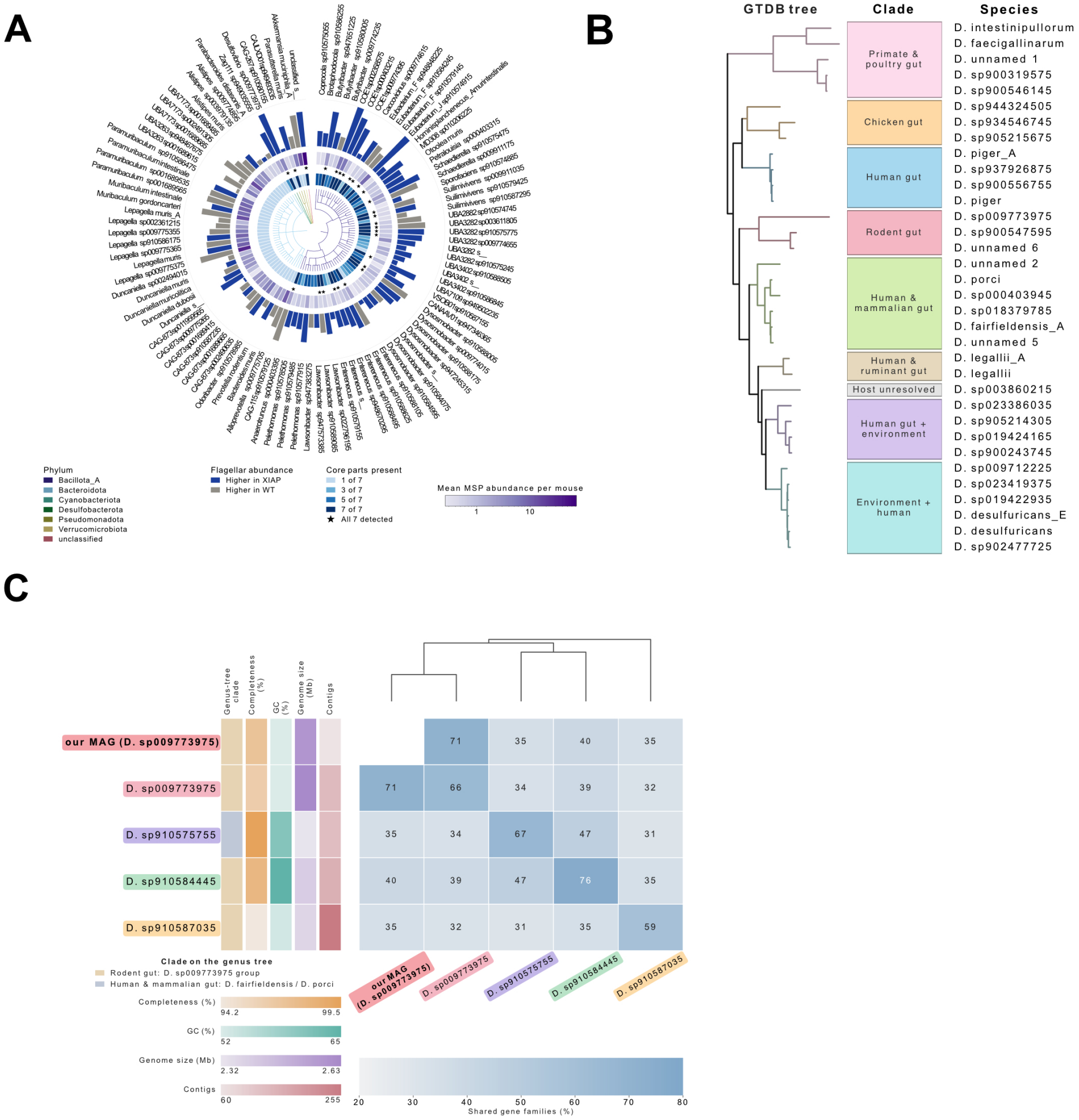
*Desulfovibrio* sp009773975 is a mouse-restricted species of the rodent-gut clade (A) Phylogeny, species abundance and flagellar gene abundance of the 101 GTDB species carrying at least one flagellar gene. Rings, from inner to outer: flagellar completeness, species abundance and flagellar abundance. Stars mark species with a complete flagellar system. Bacillota contains the most flagellated species. (B) GTDB reference tree of Desulfovibrio spp., showing that the MAG of interest falls within the rodent-gut clade. (C) Gene families shared between species of the rodent-gut clade, shown as the median Jaccard index across genome pairs. The diagonal gives within-species values. (D) Dietary polysaccharide pathways differing between WT and Xiap^-/-^ mice, from MaAsLin3 analysis of metagenomic data (E) Schematic of the pipeline used to classify flagellins of the MAG of interest as TLR5-silent or TLR5-activating and as G1 or G2. FliC was used as a template to build a cD0 profile, which was then applied to reference sequences from Clasen et al. and Duck et al. and to the MAG’s flagellins. (F) Pairwise alignment of the top-scoring Clasen et al. flagellins whose cD0 domain is similar to that of the MAG of interest.

**Figure S2.**
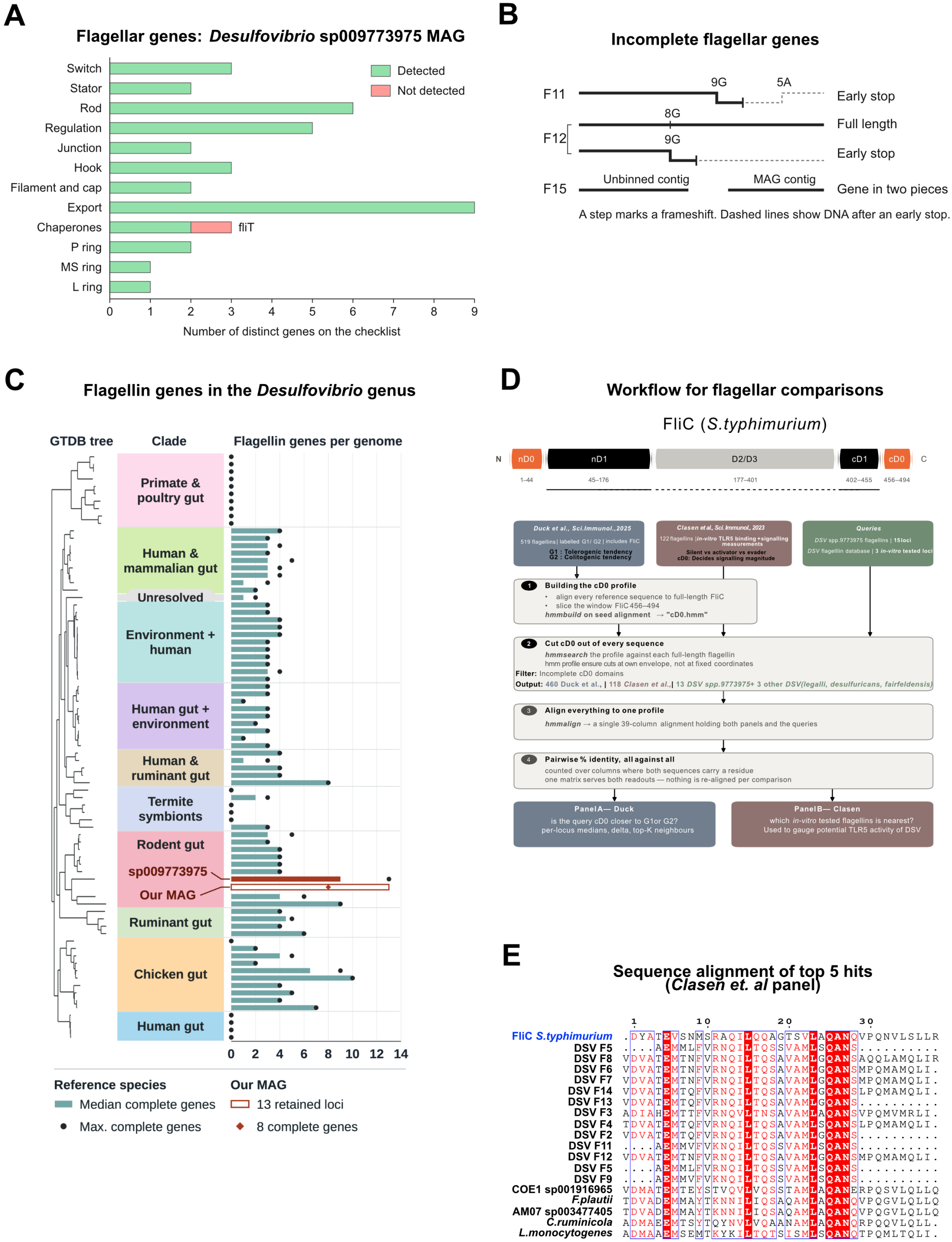
Characterisation of flagellar genes and flagellin diversity in *Desulfovibrio* sp009773975. (A) Distribution of 39 flagellar genes analysed within the *Desulfovibrio* sp009773975 MAG, categorised according to their structural and functional roles. Green and red bars indicate the number of genes detected and not detected, respectively. The flagellar chaperone *fliT* was the only gene not detected. (B) Coding sequence disruptions in flagellin loci F11, F12 and F15. F11 shows a frameshift at a 9G tract followed by a premature stop codon. F12 shows the full-length (8G) and truncated (9G) alleles. F15 is shown in two fragments located on an unbinned contig and a MAG contig. Steps indicate frameshifts and dashed lines indicate DNA downstream of premature stop codons. Schematics are not drawn to scale. (C) Flagellin gene copy numbers across *Desulfovibrio* species. Species are ordered according to the GTDB phylogeny, with coloured blocks indicating phylogenetic clades. Bars show median complete genes, black dots indicate maximum, and *Desulfovibrio* sp009773975 is marked in red, with 13 loci and eight complete predicted genes in our MAG. The red outlined bar and diamond indicate the 13 retained flagellin loci and eight predicted complete genes in our MAG, respectively. (D) Schematic of the workflow for the comparison of *Desulfovibrio* sp009773975 to references from two studies (*Clasen et. al, 2023 and Duck et al., 2025*) (E) Sequence alignment of the top flagellins from the *Clasen et. al, 2023* that are most similar to those of the *Desulfovibrio* sp009773975. Default MEGA parameters were used for amino acid alignment.

**Figure S3.**
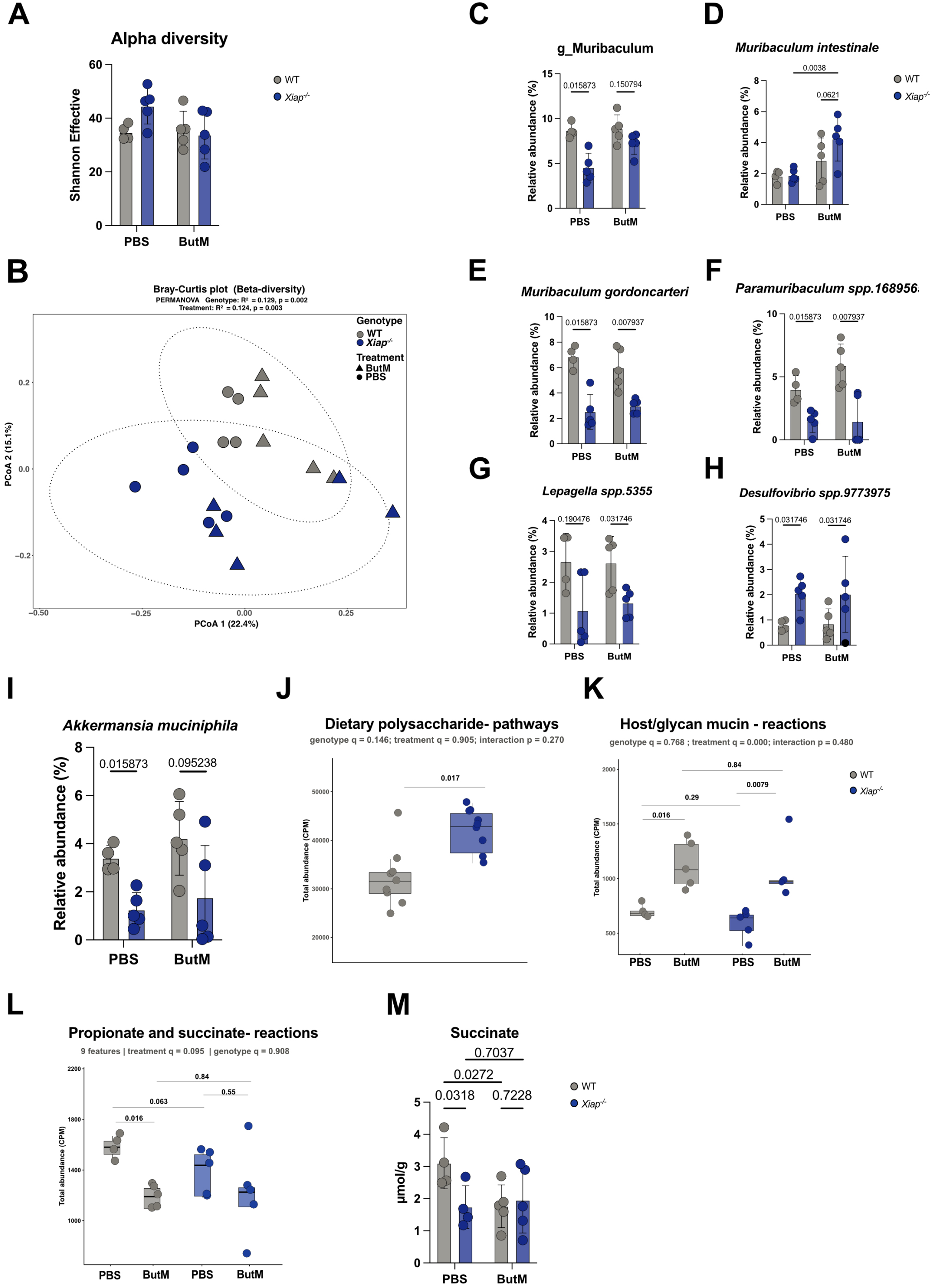
Treatment with butyrate modulates immune responses and functional microbial profiles (A) Alpha diversity from 16S rRNA amplicon sequencing of the butyrate treatment experiment (Fig. 5). (B) Bray-Curtis dissimilarity from metagenomic data of the same experiment, showing differences in community composition by genotype and by treatment. (C) Relative abundance of the genus *Muribaculum*, which returns to WT levels after butyrate treatment (D) *Muribaculum intestinale*, which accounts for the shift in (D) did not differ between genotypes in PBS-treated mice; (E-G) other members of the genus show no comparable change post treatment. (H) Relative abundance of *Desulfovibrio sp. 9773975* remains altered but (I) *Akkermansia muciniphila*, is partially rescued, despite (J)-(K) an increase in pathways relating to dietary polysaccharide metabolism and host glycan/mucin degradation in treated mice. (L) Propionate/Succinate reactions decrease after treatment in WT but not significantly in *Xiap^-/-^*. Kruskal-Wallis followed by Dunn’s post hoc test; significance threshold p < 0.05 for microbial pairwise abundance comparisons; PERMANOVA for (B). For pathways: Wald tests with BH-FDR was used.

**Figure S4.**
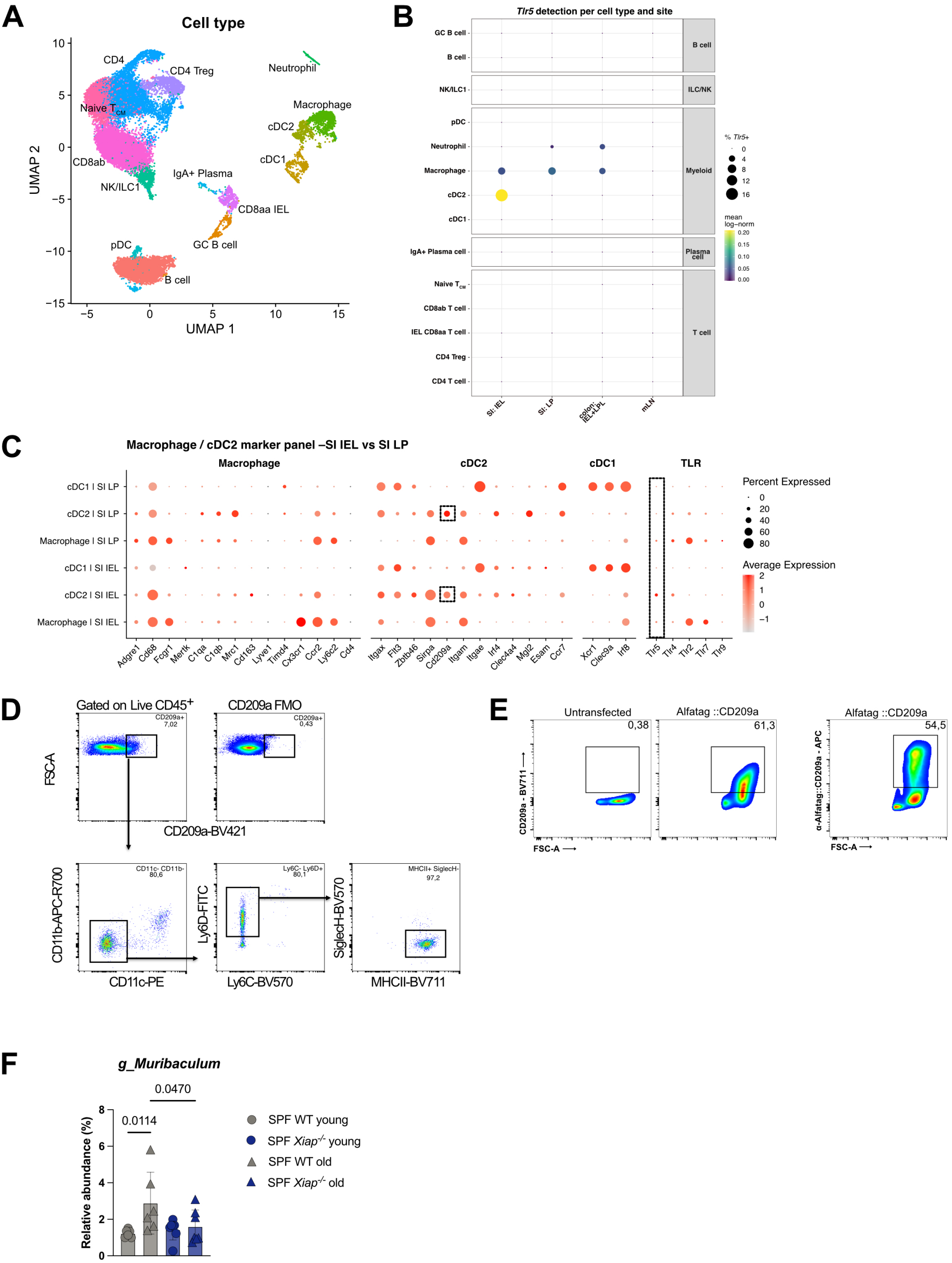
Treatment with butyrate modulates immune responses and functional microbial profiles (A) UMAP of cell type annotations of WT mice from GSE183885. (B) Expression of *Tlr5* in the small intestinal intraepithelial layer (IEL) and lamina propria layer (LPL), and in the colon and mesenteric lymph nodes (mLN) of WT mice. The highest expression is in small intestinal cDC2 and macrophages. (C) Markers used for identifying Macrophages, cDC2 and cDC1 in the murine gut. *CD209a* and *Tlr5* are marked in dashed black boxes. Cd209a is high insmall intestinal cDC2. (D) Gating strategy and fluorescence-minus-one (FMO) control for CD209a. (E) Staining of HEK-293T cells transfected with an ALFA-tag::CD209a construct, with the anti-CD209a antibody (left) and an anti-ALFA-tag antibody (right). (F) Relative abundance of the genus *Muribaculum* in SPF mice, which decreases as in passively colonised animals (Fig. 6) but only in older animals, possibly due to cleaner conditions. Kruskal-Wallis followed by Dunn’s post hoc test; significance threshold p < 0.05

**Figure S5.**
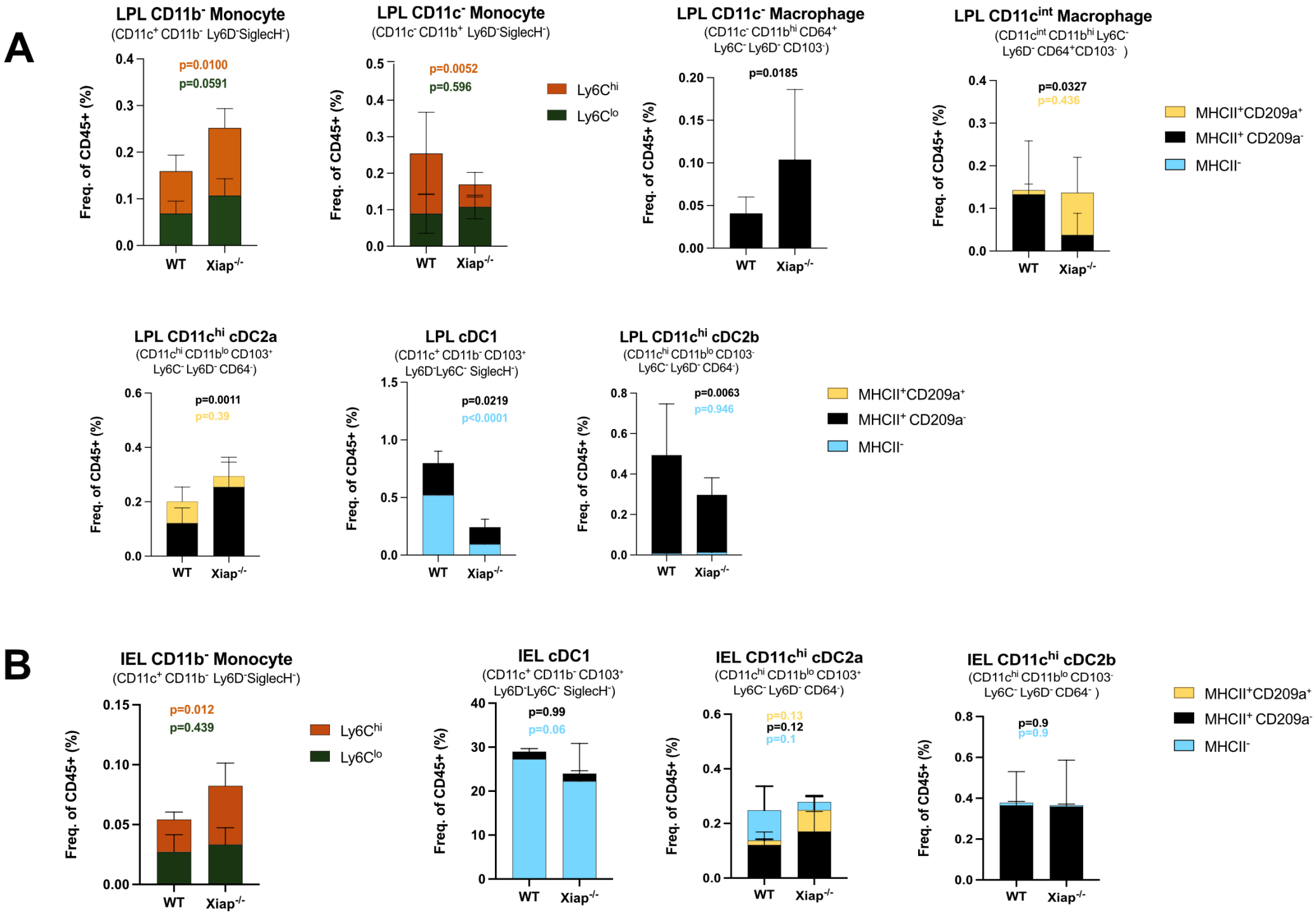
Myeloid cell composition of WT and Xiap-/- housed in the SPF facility. Myeloid cell composition in the LPL (A) and IEL (B) of the ileum of *Xiap*⁻^/^⁻mice. All panels were tested with Mann-Whitney tests.

