## Supplementary material for "XIAP deficiency and a sulfidogenic ecotype limit butyrate availability in the ileum": Methodology

### Mice

C5Bl6/J WT*,* $Xiap^{-/-}$, $Nod2^{-/-}$ and $IL10^{-/-}$ [1–3] were bred and maintained under either conventional or specific pathogen–free conditions at the TUM Klinikum, School of Medicine, TUM, according to the guidelines of the Federation of Laboratory Animal Science Association. Mice were housed with a light:dark cycle of 12 hours, ambient temperature of 24°C, and humidity of 55%. At the end of the experiment, mice were euthanised, and organs were collected for analysis. All mice were authorised by permission of the District Government of Upper Bavaria (License number 4-017-18)

### Mouse colonisation experiments

Germ-free (GF) male and female C57BL/6JZtm (WT) and B6.129-$Xiap^{tm1Thsn}$ ($Xiap^{-/-}$) mice were obtained from the Central Animal Facility of Hannover Medical School (Hannover, Germany). GF animals were maintained and bred in plastic film isolators (Metall+ Plastik GmbH, Radolfzell-Stahringen, Germany) under sterile housing conditions. The environment of the animal rooms was controlled and standardised with 21 ± 2°C temperature, 50% ± 5% relative humidity, and a 14:10 h light:dark cycle. At the age of five to eight weeks, GF mice were transferred to the conventional animal facility at the Technical University of Munich, Hospital Rechts der Isar (Munich, Germany). Mice were acclimatised for 3-4 days, after which passive colonisation was initiated by transferring spent bedding from conventionally housed, in-house-bred mice into the recipient cages. Spent bedding was transferred twice weekly for 3 weeks. Following this, mice were maintained under standard housing conditions for an additional week in accordance with the guidelines of the Federation of European Laboratory Animal Science Associations (FELASA) and euthanised.

### Butyrate treatment

Following passive colonisation, mice were orally gavaged with either 150 µL phosphate-buffered saline (PBS) or butyrate micelles (ButM; 600 mg/kg; ClostraBio, Inc.). The ButM formulation was administered in a volume of 150 µL per mouse. Following the treatment period, mice were euthanised for organ harvest. Caecal content was collected for 16S rRNA sequencing/metabolomics, ileum for histology and transcriptomics. All animal experiments were conducted with approval from the District Government of Upper Bavaria, Germany (License no. Vet_02-24-33).

### Histology

The ileum was isolated, stool content was flushed with PBS and cut open longitudinally. The tissue was rolled onto a wooden stick (“swiss roll”) beginning at the distal end and was fully submerged in Antigenfix solution (DiaPath #P0016) for a minimum of 48hrs. Following this, the tissue was dried, dehydrated, fixed, embedded , cut and then stained for Periodic Acid Schiff (PAS) and TLR5.

## 16S

Caecal content/ Ileal content was collected, weighed and frozen at -80°C until processed. Sample processing, library preparation and sequencing (Illumina MiSeq) were carried out as described previously[4]. Bioinformatic analysis was performed in R using Rhea [5](https://lagkouvardos.github.io/Rhea/).

### Targeted short-chain fatty acid (SCFA) measurement by LC-MS/MS

SCFAs were quantified using the 3-nitrophenylhydrazine (3-NPH) derivatisation method [6]. Briefly, 40 µL of extract and 15 µL of isotopically labelled internal standards (ca. 50 µM) were combined with 20 µL of 120 mM EDC-HCl in 6% pyridine and 20 µL of 200 mM 3-NPH-HCl. The mixture was incubated for 30 min at 40 °C with shaking at 1000 rpm in an Eppendorf ThermoMixer (Eppendorf, Hamburg, Germany), after which 900 µL of acetonitrile/water (50/50, v/v) was added. Samples were centrifuged at 13,000 rpm for 2 min, and the clear supernatant was used for analysis.

The measurement was performed using a QTRAP 5500 triple quadrupole mass spectrometer (Sciex, Darmstadt, Germany) coupled to an ExionLC AD (Sciex, Darmstadt, Germany) ultrahigh performance liquid chromatography system[7] . The electrospray voltage was set to −4500 V, curtain gas to 35 psi, ion source gas 1 to 55psi, ion source gas 2 to 65psi, and source temperature to 500 °C. MRM parameters were optimized using commercially available SCFA standards. Chromatographic separation was carried out on a Kinetex C18 column (100 × 2.1 mm, 100 Å, 1.7 µm; Phenomenex, Aschaffenburg, Germany) using 0.1% formic acid in water (eluent A) and 0.1%formic acid in acetonitrile (eluent B). The injection volume was 1 µL and the flow rate 0.4 mL/min. The gradient started at 23% B, held for 3 min, increased to 30% B at 4 min and to 40% B at 6.5 min, then switched to 100% B at 7 min and held for 1 min. At 8.5 min, the column was re-equilibrated at starting conditions. The column oven was maintained at 40 °C and the autosampler at 15 °C. Instrument control and data acquisition were performed with Analyst 1.7 software (Sciex, Darmstadt, Germany), as previously described.

### Bulk-RNA sequencing

RNA from tissue/organoids was isolated using a commercially available kit (NucleospinRNA, Machery Nagel #7409555) as per manufacturer’s instructions. Library preparation and sequencing were carried out as previously described.[8]

### Flow-cytometry analysis and sorting of immune cells

The ileum was isolated, flushed with phosphate-buffered saline, and cut into approximately 1-cm pieces. Tissue pieces were washed twice at 37°C with agitation in calcium- and magnesium-free Hank’s Balanced Salt Solution (HBSS; Sigma-Aldrich, #H6648; hereafter HBSS w/o) supplemented with 10 mM HEPES, 1 mM dithiothreitol (DTT), 5 mM EDTA, and 5% fetal calf serum (FCS). A final 20-min wash was performed in HBSS w/o supplemented with 10 mM HEPES.

The supernatant from each wash step was collected, passed through a mesh sieve, and centrifuged at 400 × *g* for 5 min at 4°C. The resulting cell suspensions were sequentially filtered through 70-µm and 30-µm cell strainers to obtain the intraepithelial lymphocyte (IEL) fraction.

Following the IEL isolation procedure, the remaining tissue pieces were enzymatically digested in HBSS supplemented with 10 mM HEPES and 5% FCS using the enzymes provided in the Lamina Propria Dissociation Kit (Miltenyi Biotec, #130-097-410). Tissue digestion was performed using the gentleMACS® Octo Dissociator with Heaters (Miltenyi Biotec, #130-134-029) according to the manufacturer’s instructions using the *m_LPDK1* program. Following digestion, the resulting cell suspension was processed as described above, including mesh filtration, centrifugation, and sequential filtration through 70-µm and 30-µm filters, to obtain the lamina propria lymphocyte (LPL) fraction.

For flow cytometric analysis, cells were incubated with Fc receptor blocking reagent (1:100) and viability dye for 20 min at 4°C. Following washing with FACS buffer, cells were stained with fluorophore-conjugated antibodies targeting mouse CD45, Ly6G, CD19, CD11c, CD11b, Ly6C, Ly6D, CD64, CD103, MHC class II, SiglecH, and CD209a.

| Sl. no | Name | Fluorochrome | Dilution | Clone | Catalog number | Brand |
|---|---|---|---|---|---|---|
| 1 | Viability | eF780 | 1:200 | | 65-0865-18 | Invitrogen |
| 2 | CD45 | BUV661 | 1:200 | 30-F11 | 612975 | BD |
| 3 | CD64 | PE-Cy5 | 1:200 | X54-5/7.1 | 139331 | Biolegend |
| 4 | CD103 | PE/Cy7 | 1:200 | 2E7 | 121425 | Biolegend |
| 5 | CD11b | APC-R700 | 1:200 | M1/70 | 564985 | BD |
| 6 | CD11c | PE | 1:200 | N418 | 117307 | Biolegend |
| 7 | Ly6C | BV570 | 1:200 | HK1.4 | 128029 | Biolegend |
| 8 | I-A/I-E | BV711 | 1:200 | M5/114 | 107643 | Biolegend |
| 9 | SiglecH | BV510 | 1:200 | 551 | 567816 | BD |
| 10 | Ly6D | FITC | 1:200 | REA906 | 130-115-212 | Miltenyi |
| 11 | Ly6G | APC Fire810 | 1:200 | 1A8 | 127669 | Biolegend |
| 12 | CD19 | PerCP/Fire806 | 1:200 | 6D5 | 115593 | Biolegend |
| 13 | CD209a | BV421 | 1:200 | MMD3 | 833007 | Biolegend |
| 14 | TruStain FcX™ (anti-mouse CD16/32) | | 1:100 | 93 | 101320 | Biolegend |

### Microbial Bioinformatics analysis

#### Shotgun metagenomic sequencing and analysis

The Caecal DNA content was sequenced (Illumina NovaSeq), paired-end, read length 2 x 150) with a depth of 3Gbp. For the analysis, METAGEAR[9] pipeline (v0.1.10, executed in Nextflow[10] v25.10.0) was used for read quality control, taxonomic and functional profiling, de novo assembly, generation of gene and protein catalogues, and construction of metagenome-species pangenome (msp) and metagenome-assembled genomes (MAGs).

### Quality Control

Quality control of the raw metagenomic reads was performed using qc_dna workflow to ensure removal of sequencing adapters, low-quality bases and host-read contamination. Adapters were trimmed using Trim Galore[11] v0.6.10 (cutadapt[12] v4.9; --paired --phred33 --quality 0 --stringency 5 --length 10). The trimmed reads were quality-filtered with KneadData[13] v0.10.0 which used Trimmomatic[14] v0.39 (HEADCROP:15, SLIDINGWINDOW:4:15, MINLEN:50) and Bowtie 2[15] for host-read removal (C57BL/6NJ reference genome, very-sensitive local mode). The resulting reads were used for all downstream analysis.

### Taxonomic and functional profiling

The microbial community composition and functional potential were characterised using a reference-based approach using the microbial_profiles workflow. Taxonomic profiles were generated with MetaPhlAn v4.1.1[16] (mpa_vJan25_CHOCOPhlAnSGB_202503), followed by conversion of species-level genome bin (SGB) profiles to Genome Taxonomy Database (GTDB, release 220)[17] nomenclature using the sgb_to_gtdb_profile.py utility provided with MetaPhlAn.

Functional profiles were generated with HUMAnN v3.9[18] (against ChocoPhlAn v201901_v31[18] and UniRef90[19] uniref90_201901b using DIAMOND[20] v2.0.15), with corresponding sample-specific MetaPhlAn profiles supplied via --taxonomic-profile argument. Gene family and pathway abundances were normalised to copies per million (CPM), and UniRef90 gene families were subsequently regrouped into MetaCyc reactions[21] (using helper scripts from HUMAnN). Only community-level (unstratified) profiles were retained for downstream analyses.

### Gene and protein catalogue

Characterisation of microbial gene repertoire by de novo assembly was performed using the gene_analysis workflow. Initially, quality-filtered reads from each sample were assembled using MEGAHIT[22] (v1.2.9), and protein-coding genes were predicted using Prodigal[23] (v2.6.3) in metagenomic mode (-p meta). The complete coding sequences from all 19 samples were then pooled (VAMB[24] v4.1.3) and clustered with CD-HIT-EST[25] (v4.8.1, parameters -c 0.95 -aS 0.90 -aL 0.90 -r 0 -B 0 -d 0 -sc 1), yielding a non-redundant gene catalogue. The catalogue genes were translated and subsequently clustered using CD-HIT[25] (v4.8.1, parameters: -c 0.90 -aS 0.80 -aL 0.80 -B 0 -d 0 -sc 1) to compile a protein catalogue. Cluster representative proteins were split into chunks of 50,000 sequences (SeqKit[26] v2.9.0, split2 -s 50000) and annotated against the Pfam database[27] using InterProScan[28] (v5.67-99.0) to identify functional domains.

Per-gene abundances were quantified by mapping quality-filtered reads to the gene catalogue. For catalogue indexing and read alignment, BWA-MEM[29] (v0.7.18) was utilized, while per-gene read counts, reads per kilobase per million mapped reads (RPKM), and length-normalized read counts per million (TPM) were calculated using CoverM[30] (v0.7.0). Genes were grouped into metagenomic-species pangenomes (MSPs) on the basis of their co-abundance profiles across samples with the aid of MSPminer[31] (v1.1.3). The abundance of each MSP was estimated as the median RPKM of constituent genes, and taxonomic classification was performed with GTDBTk[32] (v2.4.0) against GTDB release 220.

### Metagenome binning and MAG recovery

Metagenome-assembled genomes (MAGs) were reconstructed using assembled contigs using classification and mag workflows. Previously assembled contigs were binned using METABAT2[33] (v2.15) and SemiBin2[34] (mouse_gut model), followed by bin refinement using Binette[35] (v1.2.1) using CheckM2[36] quality estimates. Bins were filtered for completeness ≥50% and dereplicated across samples at 95% average nucleotide identity (ANI) using dRep[37] with skani[38] (v0.2.2). Taxonomic classification of representative MAGs was conducted via GTDB-Tk (v2.4.0) against GTDB release 220, while abundance estimations per sample were performed using CoverM.

For comparative genomic analysis, the representative *Desulfovibrio* sp009773975 MAG (MY5346_19_paired_bin10) was retained from a PBS-treated *Xiap*$^{-}/^{-}$ mouse along with unbinned contigs from the same sample were retained for subsequent flagellin characterisation.

### Statistical analysis of taxonomic and functional profiles

All statistical analyses were performed in R[39] (v4.5.3) using vegan[40] (v2.7.5) and MaAsLin 3[41] (v1.2.0). Comparison between groups were performed by two-sided Mann–Whitney *U* test, with Benjamini–Hochberg correction[42].

#### Microbial diversity composition and differential abundance

Alpha diversity was quantified with Shannon effective number of species[43] and compared between different groups (genotypes and treatments). Beta diversity was assessed on Bray-Curtis dissimilarities visualised by principal coordinates analysis (PCoA), and differences tested by PERMANOVA[44] (adonis2, 999 permutations) fitted separately for genotype and treatment. Homogeneity of multivariate dispersion was evaluated using PERMDISP[45] (betadisper, 999 permutations).

Species were filtered for prevalence, and comparison was made across two contrasts: (1) genotypes within each treatment, (2) treatment within each genotype. The genus *Muribaculum* and its predominant constituent species were additionally examined to characterise the response to butyrate treatment. The genus *Muribaculum* and its constituent species were specifically examined to characterise their response to butyrate treatment.

#### Multivariable association testing

The associations between host genotype and butyrate treatment were predicted invidually for microbial species, metabolic gene families and pathway abundances with host genotype and butyrate treatment were examined using MaAsLin 3. A total of three models were fitted: (1) ~ Genotype; (2) ~ Treatment; (3) ~ Genotype + Treatment ; and associations with a $q$-value $< 0.1$ were deemed significant. WT and PBS were used as reference levels for genotype and treatment, respectively.

### Flagellar genes of the microbial community

#### Identification and classification of flagellar and chemotaxis genes

KEGG Orthology (KO)[46] identifiers associated with bacterial flagellar assembly (ko02040) and chemotaxis (ko02030) were systematically retrieved via the KEGG REST API[46]. These identifiers were meticulously mapped to their corresponding Pfam accessions using UniProt[47] protein annotations. This curated list, supplemented with additional flagellar-associated protein families, resulted in 37 Pfam accessions corresponding to 31 gene annotations (Supplementary Table 1). These accessions were used to identify putative flagellar genes in the protein catalogue. In instances where proteins lacked a direct Pfam annotation, the annotation was transferred from the corresponding representative CD-HIT cluster. The annotated proteins were subsequently linked to their corresponding coding sequences in the gene catalogue, and assigned taxonomic annotations were obtained from the GTDB-Tk classifications of their respective MSPs.

#### Quantification and differential abundance of flagellar genes

The relative abundance of flagellar genes was calculated as the percentage of total TPM attributed to unique flagellar genes in each sample. Species-specific abundances were calculated by summing TPM values of flagellar genes assigned to each species.

Community-wide fold change was calculated as the ratio of the median abundances in *Xiap*$^{-}/^{-}$ and WT mice, irrespective of treatment. To evaluate the specificity of this difference, fold changes were calculated for 200 equally sized gene sets randomly sampled without replacement from genes detected in at least one sample (pandas[48] sample, seeds 0–199) and compared with flagellar ratio.

For each flagellar gene annotation, TPM values were aggregated per sample, and $\log_2$ fold changes were computed following the addition of 0.01 TPM to each median for the genotypes. Genotypes were compared using two-sided Mann–Whitney $U$ tests (SciPy[49] mannwhitneyu), with Benjamini–Hochberg correction across gene annotations (adjusted $P < 0.05$).

#### Taxonomic distribution and completeness of flagellar systems

For each species in the MSP catalogue, flagellar gene TPM values were summed per sample. The species were ranked according to average abundance across two genotypes (Mann–Whitney $U$ test with Benjamini–Hochberg correction (FDR $< 0.05$)), and the top 20 species were selected. A species was considered to harbour a complete flagellar system at the component level if at least one gene was identified for each of seven core components (filament, hook, rod, MS ring, switch, stator and export apparatus).

### Characterisation of *Desulfovibrio* sp009773975 pangenome

#### Pangenome quality and flagellar gene annotation

Protein sequences assigned to the *Desulfovibrio* sp009773975 pangenome (msp_021) were extracted from the translated gene catalogue using SeqKit (v2.13.0). Core and accessory genes were identified from previous MSPminer results. Pangenome completeness and contamination were estimated using CheckM2 (v1.1.0, predict --genes) against the CheckM2 DIAMOND database (uniref100.KO.1.dmnd).

#### Flagellar system completeness

To distinguish flagellar proteins sharing conserved Pfam domains, 22 TIGRFAM/NCBIfam[50,51] profile hidden Markov models representing flagellar structural and assembly proteins were selected to complement the Pfam annotations (Supplementary Table 2). Models were retrieved through the InterPro API[52] (entry/ncbifam/<accession>/?annotation=hmm, model version .1) and searched against the predicted proteins of msp_021 using HMMER[53] (v3.4, hmmsearch --cut_nc). The match with the highest full-sequence bit score was retained per protein, with gene-specific Pfam annotations used in the absence of a qualifying match. Direct gene-specific Pfam and TIGRFAM assignments were classified as high confidence, while annotations inferred from cluster representatives or assigned only to the rod component were classified as medium confidence. Flagellar system completeness was calculated as the proportion of assessable genes in the curated flagellar gene checklist identified in msp_021.

Genes annotated as FliC were extracted from the *Desulfovibrio* sp009773975 pangenome (msp_021) using SeqKit. The corresponding protein sequences were examined for the presence of N-terminal (PF00669) and C-terminal (PF00700) flagellin domains.

### Comparative genomics of *Desulfovibrio*

#### Addition of mouse species to reference genome database

The *Desulfovibrio* genome collection of Zheng et al. (2026)[8], comprising public isolate genomes and metagenome-assembled genomes (MAGs), was re-annotated against GTDB release 226 with GTDB-Tk (v2.4.1, classify_wf). The updated database was then compared with GTDB (release 226) to identify previously unrepresented species, including those associated with mouse hosts. Notably, the species assignment of msp_021 remained consistent between releases 220 and 226, prompting the retention of 226 for the most recent GTDB annotation of the database. Genome assemblies for all available GTDB accessions of the missing species were retrieved via the NCBI Datasets API[54]. Associated metadata, including host, isolation source and country of origin, were obtained from NCBI BioSample records and supplemented with BioProject[55] information where necessary.

Genome completeness and contamination were estimated with CheckM2 (v1.1.0; DIAMOND database uniref100.KO.1), whose Prodigal (v2.6.3) protein predictions were retained for all later analyses. The original and additional genomes were dereplicated independently using dRep (v3.6.2) with skani (v0.2.2), applying a threshold of 99.9% average nucleotide identity (ANI) and ≥90% alignment coverage. Quality thresholds were set (>90% completeness and <5% contamination). The highest-scoring genome meeting both criteria was retained from each cluster.

Of the 2,658 genomes in the original collection, 1,951 genomes representing 52 species were retained following quality filtering and dereplication. Of the 209 additional genomes identified through GTDB, 108 passed quality filtering, yielding 72 non-redundant genomes representing 26 additional species. The final database comprised 2,023 genomes spanning 78 species, with mouse-derived genomes increasing from 12 to 49 across three and five species, respectively.

Seven genomes without a species-level assignment were grouped into six provisional species by single-linkage clustering at ≥95% ANI with ≥50% alignment coverage, each group confirmed to share <95% ANI with every named species. MAG for *Desulfovibrio* sp009773975 recovered from the cohort was placed on this tree using GTDB-Tk (classify_wf --skip_ani_screen). To assess the relationships among strains of *Desulfovibrio* sp009773975, pairwise ANI values were calculated through the skani tool, and a neighbour-joining tree was constructed from the ANI distances; the tree was then midpoint-rooted using scikit-bio[56] (v0.7.4).

### Gene family clustering and functional annotation

Proteins predicted by Prodigal (v2.6.3) during CheckM2 analysis were clustered into gene families using MMseqs2[57] (v17-b804f, easy-cluster) at 90% amino acid identity for within-species comparisons and 50% for between-species comparisons, with ≥80% bidirectional sequence coverage (-c 0.8 --cov-mode 0). Representative proteins were annotated against eggNOG v5[58] using eggNOG-mapper[59] (v2.1.12, -m diamond).

Gene names and KEGG Orthology (KO) assignments were transferred to all members of the corresponding gene family.

### Comparison of gene repertoires among mouse-associated *Desulfovibrio* species

Gene repertoires were compared across 49 genomes representing four mouse-associated *Desulfovibrio* species. Predicted proteins were clustered into gene families using MMseqs2 (v17.b804f) at ≥50% amino acid identity and ≥80% bidirectional coverage (--min-seq-id 0.5 -c 0.8 --cov-mode 0). Pairwise Jaccard similarity was calculated from gene family presence–absence profiles and summarised as the median across genome pairs within and between species. The *Desulfovibrio* sp009773975 MAG recovered in this study was treated separately. Hierarchical clustering was performed using average linkage based on Jaccard dissimilarities.

### Gene repertoire comparison and identification of species-specific orthologous groups

Gene repertoires were compared using pairwise Jaccard similarity based on gene family presence-absence, summarised as the median across genome pairs for each species pair. Cohort-acquired *Desulfovibrio* sp009773975 MAG was treated as a separate entry.

Gene families were grouped according to their eggNOG orthology assignments. Groups present in at least 80% of *Desulfovibrio* sp009773975 genomes but absent from the other three mouse-associated species were selected. To account for incomplete gene annotation, groups were excluded if their corresponding KEGG orthologues were detected in any comparison genome or if homologues were identified in ≥50% of comparison genomes using TBLASTN[60] (BLAST+ v2.17.0, E-value $\leq 10^{-10}$, ≥45% identity and ≥70% query coverage). The remaining groups were combined according to their annotated functions.

### Identification of flagellar and chemotaxis genes

Flagellar and chemotaxis genes were identified from the eggNOG annotations of individual *Desulfovibrio* genomes and grouped by structural or functional components, as described in the community-level analysis (Supplementary Table 1). Gene presence and copy number were subsequently compared across genomes.

### Identification and characterisation of flagellins

Candidate flagellins were identified from eggNOG annotations of the cohort-acquired *Desulfovibrio* sp009773975 MAG on the presence of Flagellin_N (PF00669) or Flagellin_C (PF00700) domains. To recover flagellin genes missed during binning, the 15 flagellin sequences (FliC) identified in msp_021 were searched against all predicted proteins from the corresponding sample assembly using MMseqs2 (v17.b804f, easy-search -s 7.5 -e 1e-5 --max-seqs 500). Unbinned contigs containing matches with ≥98% amino acid identity and ≥90% target coverage were assessed for sequencing depth and read links to the MAG using SAMtools[61]. Fragmented flagellin genes were underwent pairwise sequence comparison via MMseqs2 (--exhaustive-search 1 -e 1e-5), and flagellin domains were verified using HMMER (v3.4, hmmsearch --cut_ga). The identifiers F1–F15 refer to these curated loci.

The coding sequences of flagellin were examined for frameshifts and insertions through the use of BLASTX and BLASTN[60]. Homopolymer-associated frameshifts in F11 and F12 were further investigated using spanning reads extracted with SAMtools (v1.24), requiring exact matches to 12-bp flanking sequences on either side. Allele frequencies were calculated per mouse, and sequences with single-nucleotide insertions or deletions were translated using Biopython[62] (genetic code 11) to assess restoration of the reading frame. F11 and F15 were excluded owing to a persistent frameshift and an insertion, respectively. F12 was retained as both intact (8G) and truncated (9G) alleles were detected. The remaining 12 putatively functional flagellins were used for comparative analysis of mouse-associated genomes.

Furthermore, predicted proteins from *Desulfovibrio* reference genomes were screened for both domains also using HMMER (v3.4, hmmsearch --cut_ga). Genes that were truncated at contig boundaries were identified using Prodigal partial-gene annotations. Only complete genes encoding both terminal domains were included in the comparison of flagellin copy numbers across genomes.

Flagellins from the cohort-acquired *Desulfovibrio* sp009773975 MAG were compared with those of human-associated *Desulfovibrio* genomes using MMseqs2 (v17.b804f, easy-search --exhaustive-search 1 -e 1e-5). Sequence similarity was calculated from MMseqs2 alignments as query coverage-weighted amino acid identity (pident × qcov). For each flagellin, the highest score per genome was retained, with unmatched queries assigned a score of zero. Median scores were calculated across genomes within each species. The 15 flagellin sequences (F1–F15) were aligned using MAFFT[63] (v7.526, L-INS-i, --localpair --maxiterate 1000). Pairwise amino acid identity was calculated across positions containing residues in both sequences. Flagellin lineages were defined by average-linkage hierarchical clustering (SciPy) of pairwise sequence dissimilarities at a threshold of 75% amino acid identity.

### Genomic context of flagellin

To examine the association of flagellin genes with mobile genetic elements, a screening was conducted on the ten genes located upstream and downstream of each flagellin locus within the same contig. This screening focused on the presence of transposases, integrases, relaxases, and genes associated with prophages, using Bakta[64] annotations as a reference. Additionally, plasmid-associated contigs were identified using geNomad[65] (version 1.7.4; database version 1.3).

### Identification and characterisation of sulfur metabolic pathways

Sulfur metabolic pathways were curated based on KEGG modules[46] M00596, M00176, M00616 and M00595, supplemented with KEGG Orthology assignments, NCBIfam annotations and the gut sulfur-gene catalogue described by Wolf et al. (2022)[66]. Pathways were classified into seven groups and subdivided into individual enzymatic steps, specifying the required genes, alternative enzymes and constituent subunits of enzyme complexes. For each gene, a profile HMM was selected from KOfam[67] (DRAM database[68], September 2025), NCBIfam or an in-house sulfur HMM library. The resulting database comprised 135 target models (122 KOfam, 11 NCBIfam and two in-house models) and 40 models representing closely related enzyme families (Supplementary Table 3).

Predicted proteins were screened using HMMER (v3.4, hmmsearch -E 1e-5). Matches were ranked by their bit score relative to the KOfam adaptive threshold or NCBIfam trusted cut-off. Models without predefined cut-offs were retained at the family level (E-value $\leq 10^{-10}$) if no competing model reached 50% of its cut-off.

An enzymatic step was considered present when at least one alternative enzyme or all required subunits of an enzyme complex were detected. Pathways were classified as complete, partial or absent when all, some or none of the required steps were detected, respectively. Apparent gene losses in dissimilatory sulfate reduction were examined for assembly gaps at contig boundaries. Sulfur oxidation and oxygen-dependent desulfonation were included as negative controls.

#### Quantification of flagellin and sulfur metabolism genes

Quality-filtered paired-end reads from each sample were mapped to the *Desulfovibrio* sp009773975 MAG and associated unbinned flagellin-bearing contigs using Bowtie 2 (v2.5.5). Alignments were sorted and indexed using SAMtools (v1.24). Gene-level coverage was estimated using inStrain[69] (v1.10.0, profile -g genes.fna -s reference.stb) and normalised per million reads in each sample. Normalised coverage was subsequently compared between WT and $Xiap^{-/-}$ mice.

### Flagellin comparisons

#### Sequence datasets

*Duck et al.* panel (consortium membership): Reference flagellins were taken from the supplementary data of Duck et al, 2023[70] (henceforth called Duck references/panel): 519 flagellin protein sequences from 163 gut bacterial genomes, together with one *Salmonella enterica* serovar Typhimurium FliC sequence as reference and positive control. G1/G2 membership was as described in the study.

*Clasen et al.* panel (measured TLR5 activity):122 gut flagellins classified as activators, silent agonists or evaders were retrieved from Clasen et al.[71] (henceforth Clasen references/panel). Protein sequences were retrieved from UniProt by accession; where a UniProtKB entry had been removed, the sequence was recovered from UniParc through the entry’s cross-reference. All 122 were available as protein sequences and entered the alignments.

#### Definition of cD0 and profile construction

cD0 was defined as *Salmonella* Typhimurium FliC residues 456–494, following Clasen et al. It was implemented as the 39 C-terminal residues of the reference flagellin rather than as absolute coordinates, so that the window is anchored on the terminus. The reference annotation used (S. Typhimurium R9_3272_R1_90371.2476_peg5325) is 506 residues, in which the window falls at 468–506; the extracted segment, SDYATEVSNMSRAQILQQAGTSVLAQANQVPQNVLSLLR, is the canonical FliC cD0. Throughout, the region was delimited by homology to that window rather than annotated independently in each genome. A profile hidden Markov model was built in two passes to overcome varying flagellin lengths (from the Duck panel only): Every Duck et al, reference sequence was aligned globally to full-length FliC (Biopython PairwiseAligner, BLOSUM62, gap open −11, gap extend −1, terminal gaps unpenalised) and projected onto FliC coordinates. The cD0 window was sliced from each projection to give a reference-anchored seed alignment. Sequences contributing fewer than 15 residues to the window were excluded from the seed. A profile HMM was built from that seed alignment (pyhmmer plan7.Builder, default parameters, against a standard amino-acid background), giving a model of 39 match positions.The resulting cD0.hmm was reused unchanged for every subsequent run and is deposited with the scripts; rebuilding it on a different input set moves the boundaries by one or two residues and the resulting identities are not comparable with those reported here.

### cD0 extraction and quality filtering

The profile was searched against every full-length sequence: both reference panels and the queries with hmmsearch, and each sequence was cut at its own best-scoring domain envelope. Reporting thresholds were set permissively (E and domain E = $1 \times 10^3$) so that selection is made on envelope score rather than on a significance cut-off.Two filters were applied. A sequence was excluded if its envelope spanned less than 70% of the model length, which indicates a partial domain and in practice marks truncated gene calls; and if more than 25 residues lay outside the envelope on the C-terminal side, which marks a fusion, an internal repeat or a mis-called stop rather than a terminal D0.

### Alignment

All retained cD0 segments: Duck panel, Clasen panel and queries together , were aligned to that same profile with hmmalign, retaining only profile match columns. This gives a single alignment of 591 sequences over 39 columns in which column $i$ is the same model match state in every sequence, so the two panels and the queries are directly comparable and no comparison requires its own alignment. No progressive aligner was used, no guide tree was inferred, and queries were not aligned pairwise to references. The pairwise step described above enters only once, in building the seed from which the profile is derived; every identity reported here is read from the profile alignment. Pairwise amino-acid identity was computed over the 39 aligned cD0 columns, counting only positions at which both sequences carry a residue.

### Comparison against the G1 and G2 consortia (Panel A)

For each query, cD0 identity was computed against every G1 and every G2 flagellin in the alignment (221 G1 and 153 G2 sequences after extraction). Genomes assigned to neither consortium were excluded from this comparison. Two complementary measures were used. The median identity of each query to all G1 and to all G2 sequences, with the paired difference (G2-G1) reported per query. Direction was summarised across queries rather than pooled, and significance was assessed with a two-sided sign test on the per-query direction, which treats the locus as the unit of observation. Additionally for each query, the K nearest consortium flagellins by cD0 identity were taken for K = 10, 20, 30, 50 and 100, and their G1/G2 composition compared with the consortium’s share of the reference set by Fisher’s exact test. The K values are nested, so these are one effect measured at five depths rather than five independent tests; no multiple-testing correction was applied across them and the sweep is reported to show that the result does not depend on where the cut falls. Mann–Whitney tests on the full identity distributions were computed but are not reported as significance values since the reference sequences are not independent observations and the resulting p-values would be inflated. Effect size, consistency of direction across queries and the nearest-neighbour enrichment are reported instead. No phylogenetic reconstruction was used to support consortium assignment. At 39 informative columns a tree is not resolvable, and the comparison is explicitly one of relative similarity, not placement.

### Comparison against the annotated Clasen panel (Panel B)

For each query, the Clasen references were ranked by cD0 identity and the ten highest-scoring recorded. Each reference’s published classification and in vitro measurements: mean TLR5 activity and mean TLR5N14 binding , were joined on UniProt accession through the retrieval table. A query was assigned to a class based on the top hit. Because cD0 governs activation magnitude rather than TLR5 binding, evaders , defined by loss of binding at D1 cannot be identified by this approach, and no query was assigned to that class.

### Software and data availability

All analyses were performed in Python 3.12 using pyhmmer 0.12.3 (providing HMMER’s hmmbuild, hmmsearch and hmmalign), Biopython 1.88, NumPy 2.4.4, SciPy 1.17.1 and openpyxl 3.1.5; figures were produced with Matplotlib 3.10.9. Visualisation of alignments was done using using ESPript 3.0 (no alignments or calculations were performed).

### Single-cell Analysis

Single-cell RNA-seq data of $Casp3/7^{\Delta IEC}$ and $Casp3/7^{fl/fl}$ littermate mice were obtained from GEO (GSE183885)[72]. The data comprise hashtag-multiplexed 10x Genomics 3′ v3 libraries of the small intestinal intraepithelial layer (SI IEL), the SI lamina propria (SI LP), colon and mesenteric lymph nodes. Cell Ranger feature-barcode matrices were analysed in R (Version 4.6.1) with Seurat 5.5.1[73]. Cells were demultiplexed by hashtag with HTODemux, and each hashtag was treated as one mouse. After removing negative cells and cross-hashtag doublets, low-quality cells were excluded (<200 genes, >3 MAD outliers per library, >40% mitochondrial reads; >10% for immune cells). Remaining doublets were removed with scDblFinder (version 1.26.9)[74]. Data were log-normalised, reduced by PCA (2,000 variable genes, 30 PCs), clustered (shared-nearest-neighbour graph, Louvain) and visualised by UMAP. No batch integration was applied because each library corresponds to a single tissue and genotype. Immune and epithelial compartments were separated by marker module scores and re-clustered independently; TCR and immunoglobulin genes were excluded from the variable genes of immune cells. Cell types were annotated using canonical marker sets, cluster markers and SingleR (version 2.14.2) with the ImmGen reference, followed by manual curation[75].

Tissue compartments were compared per site with propeller (speckle 1.12.0), using mice as replicates[76]. Differential expression was assessed by pseudobulk DESeq2 (version 1.52.0) on counts summed per cell type, site and mouse, followed by Hallmark gene-set enrichment analysis with fgsea (version 1.38.0)[77,78].

### *Tlr5* co-expression analysis

Cells with ≥1 *Tlr5* UMI were defined as $Tlr5^{+}$. In populations with *Tlr5* detected in ≥5% of cells, genes co-expressed with *Tlr5* were identified separately for each site in three ways. (1) Spearman correlation with *Tlr5*. (2) Wilcoxon test of $Tlr5^{+}$ versus $Tlr5^{-}$ cells. (3) Pseudobulk DESeq2 comparison of $Tlr5^{+}$ versus $Tlr5^{-}$ cells within each mouse (~ mouse + Tlr5 status).Genes supported by at least two approaches were considered co-markers, and epithelial genes were flagged as possible ambient contamination. For macrophages and cDC2 in SI IEL and SI LP, marker genes were determined with FindAllMarkers. Co-detection of *Tlr5* and *Cd209a* was tested with Fisher's exact test and, per mouse, by paired t-test of the fraction of $Cd209a^{+}$ cells among $Tlr5^{+}$ versus $Tlr5^{-}$ cells.
